# Resolving the SARS-CoV-2 antigenome reveals stand-specific regulation of viral RNAs

**DOI:** 10.64898/2026.12.09.772044

**Authors:** Yiyang Zhou, Shilu Malakar, Ambarish C. Varadan, Yani P. Ahearn, Rose M. Langsjoen, Stephanea Sotcheff, Nandadeva Lokugamage, Angelica L. Morgan, Kumari G. Lokugamage, Christopher J. Neufeldt, Mehul S. Suthar, Andrew L. Routh, Vineet D. Menachery

## Abstract

Antigenomic RNA (-vRNA) is a critical replication intermediate of positive-sense RNA viruses. Yet its low abundance limits in-depth characterization. Here, we developed a strand-specific approach (“-vRNA Tiled-ClickSeq”) that enables high-resolution profiling of the coronavirus antigenome. With SARS-CoV-2, -vRNA TCS increased antigenome detection by >1600-fold and revealed that -vRNA is not simply a mirrored template for RNA synthesis. Instead, antigenome and genome (+vRNA) exhibited distinct mutational patterns, subgenomic mRNA compositions, and recombination landscapes. Using a complementary 3’-hydroxyl sequencing method, we showed that viral endoribonuclease NSP15 preferentially modulated -vRNA, shaping -vRNA cleavage and U-rich recombination. We also identified distinct RNA termination architectures, with longer, bimodally distributed +vRNA poly(A) tails and shorter, heterogenous -vRNA poly(U) headers flanked by recombinant viral sequences. Finally, we demonstrate the applicability of -vRNA TCS to West Nile virus and Chikungunya virus. These data establish the antigenome as a distinctly regulated and underexplored dimension of RNA virus biology.

## Introduction

For positive-sense single-stranded RNA viruses, anti-genomic RNA (-vRNA) is a critical lynchpin in the viral life cycle. A key replication intermediate, -vRNA serves as the template to generate new viral RNA genomes and orchestrates the transcriptional program of virus infection^1^. Like other single-stranded RNA viruses, coronaviruses (CoVs) synthesize full length -vRNA from plus-stranded genomic RNA (+vRNA) following entry^2^. The full length -vRNA subsequently directs the production of progeny plus-stranded genomes and sub-genomic message (sgmRNA) required for structural and accessory gene expression^3^. As a result, every newly synthesized positive sense RNA, whether genomic or subgenomic, is ultimately derived from a -vRNA template.

Despite its importance, the underlying mechanisms governing CoV RNA replication and transcription remain unresolved. During infection, the CoV polymerase complex generates both full length and subgenomic antigenomes through coordinated continuous and discontinuous RNA synthesis [reviewed in^1^]. As a hallmark of CoV replication, discontinuous RNA synthesis involves template switching at transcription regulatory sequences (TRS), producing a nested set of sgmRNA species that share common terminal sequences but encode distinct viral proteins^2^. Decades of CoV research has combined findings from disparate studies to establish replicative mechanisms used broadly by CoVs, including leader/body junctions, TRS-dependent template switching, replication intermediates, and more^1,2,4–6^. Yet much of this framework for CoV RNA replication and transcription preceded modern sequencing technologies, leaving the antigenomic component of the amplification cycle poorly characterized at nucleotide resolution.

Compared with the genomic RNA that has been subject to heavy interrogation, CoV -vRNA has historically been underexplored largely stemming from technical limitations^7^. Antigenomic RNAs are transient during replication cycles and extremely low in abundance relative to both viral genomic RNA and host transcripts, making their recovery by conventional sequencing inefficient. Amplicon targeted sequencing approaches generally use paired-primer sets, limiting strand-specific discoveries^8^. Previous approaches for studying -vRNA such as RT-PCR and northern blotting provided qualitative snapshots of pre-defined regions, limiting their insight into genome-wide architecture^5,6^. Consequently, fundamental questions regarding antigenome composition, transcriptional organization, replication fidelity, RNA recombination and terminal RNA structures are still largely unresolved. Perhaps even more importantly, it remains unanswered how these antigenomic elements have the potential to influence the +vRNA counterparts and, more broadly, viral evolution and host immune recognition.

Here, we overcome longstanding barriers to examining the CoV antigenome by leveraging novel sequencing technologies. We developed -vRNA Tiled-ClickSeq (TCS), a strand-specific sequencing platform that enables genome-wide, high-resolution mapping of SARS-CoV-2 -vRNA without RNA enrichment. With -vRNA TCS, we revealed that there are fundamental differences between genomic and antigenomic RNA populations, including strand specific variation in mutations, sgmRNA production and RNA recombination. We also developed 3’OH sequencing (3’OH-seq), a method that profiles terminal processing and nucleolytic activity on both +vRNA and -vRNA. We revealed unique, strand-specific regulation of RNA terminal structures as well as a critical role for CoV non-structural protein 15 (NSP15) in regulating -vRNA replication. Together, these complementary approaches reveal that the coronavirus antigenome is not simply a passive mirror of the genomic RNA, but rather a regulated entity that shapes RNA replication, transcription, recombination, and genome diversification. Finally, we demonstrate that these methods can be readily adapted to examining the antigenome of both a flavivirus (West Nile virus) and an alphavirus (chikungunya virus). Together, the work highlights a broadly applicable framework for interrogating antigenome biology across diverse viral families.

## Results

### A novel strategy to sequence the SARS-CoV-2 anti-genome

Conventional molecular approaches (i.e. northern blotting or qRT-PCR) provide limited insight into viral antigenomic RNA (-vRNA) because they target predefined sequences and cannot reveal unexpected features of the coronavirus antigenome. Similarly, standard NGS using random primers captures only a minute fraction of CoV -vRNA due to its limited abundance relative to both +vRNA and host RNA. As an example, we sequenced SARS-CoV-2–infected Vero E6 cells (WA1 strain, MOI = 0.01, 48 hours post infect (hpi)) using random primed NGS and found <0.01% of the total mapped reads were derived from -vRNA, corresponding to an estimated ∼1000:1 +vRNA:-vRNA ratio (**Fig. 1a**). Under these conditions, a standard 50 million read library yields sparse and discontinuous coverage across -vRNA, making the -vRNA landscape difficult to resolve (**Fig. 1b**). Template manipulations also introduce sequencing artifacts and coverage bias that obscure the true architecture of -vRNA. An optimal sequencing strategy must therefore be strand-specific, highly sensitive, and minimize manipulation of the -vRNA template.

**Figure 1.**
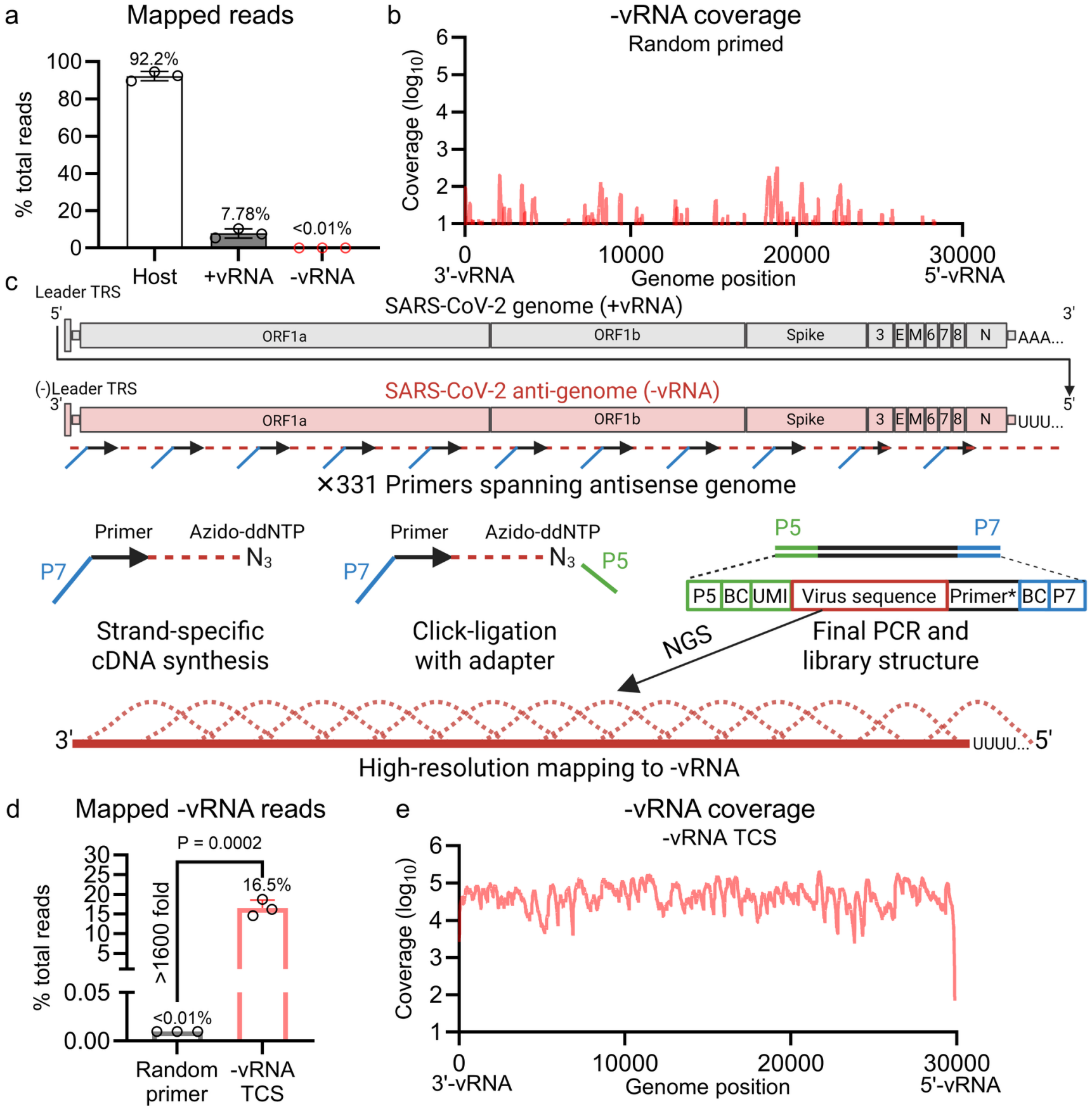
-vRNA Tiled-ClickSeq enables high-specificity, high-resolution mapping of SARS-CoV-2 antigenomic RNA. (a) Total cellular RNA of SARS-CoV-2 infected Vero cells (MOI= 0.01, 48 hpi) sequenced with random primers and mapped to host (white), +vRNA (grey), or -vRNA (red). (b) Genome coverage of -vRNA (red) from a conventional random-primed sequencing at each position across the SARS-CoV-2 antigenome (normalized to 50M reads). (c) Schematic of the -vRNA TCS workflow: -vRNA TCS uses 331 reverse primers tiled across SARS-CoV-2 -vRNA and the ClickSeq platform to generate strand-specific cDNAs that are terminated by azido-ddNTPs. Click-ligation adds P5 adapters, and subsequent PCR produces tiled dsDNA libraries containing P5/P7 adapters, dual barcodes (BC), and (N)_12_ UMIs. No RNA enrichment or fragmentation is required. *Primer sequences are trimmed off after bioinformatic processing. (d) Detection of SARS-CoV-2 antigenome by -vRNA TCS (red) or with random-primed sequencing (grey) demonstrates >1600-fold improvement in detection. (e) Coverage of SARS-CoV-2 antigenome using -vRNA TCS (red) at each position across the -vRNA (normalized to 50 M sequenced reads). Schematic in (c) is created with BioRender.

Building on Tiled-ClickSeq (TCS), a click-chemistry based platform to sequence SARS-CoV-2 positive strand viral RNA^9^, we developed **“**-vRNA TCS”, a method to selectively and efficiently sequence SARS-CoV-2 antigenomic RNA (**Fig. 1c**). Our approach uses an equimolar pool of 331 directional (3’->5’) primers spanning the entire SARS-CoV-2 anti-genome (**Fig. 1c**). Each primer consists of a partial Illumina i7 adapter, a 4-nt spacer, and a 20-25 nt -vRNA specific sequence. A reverse transcription reaction with this -vRNA primer panel is performed in the presence of sub-stoichiometric amounts of 3’azido-ddNTPs that terminate cDNA synthesis, providing cDNA fragments of defined lengths without fragmentation of the viral RNA template^10,11^, preserving -vRNA integrity. Click-ligation of 3’-azido-terminated cDNA fragments to alkyne-functionalized Illumina p5 adaptors containing Unique Molecular Identifiers (UMIs) is performed, followed by PCR amplification with dual-indexed i5/i7 primers. The final libraries subsequently incorporate sequencing adapters, dual barcodes, unique molecular identifiers (UMIs), and viral sequences that map strand specifically to SARS-CoV-2 -vRNA (**Fig. 1c**).

To evaluate our new approach, we applied the -vRNA TCS to the same infected Vero E6 RNA sample analyzed by random primed sequencing (**Fig. 1a&b**). We found that -vRNA TCS yielded 16.5% reads that map to SARS-CoV-2 -vRNA, representing a >1600-fold improvement over the random-primed approach (**Fig. 1d**). Importantly, the gain in -vRNA reads enabled high-resolution profiling across the SARS-CoV-2 -vRNA landscape (**Fig. 1e**). Our results show that most genomic positions achieve >10^4^ coverage with a standard 50 M read throughput library, a marked improvement over previous approaches^12^. Together, our results demonstrate the utility of -vRNA TCS to capture the comprehensive SARS-CoV-2 antigenome landscape.

Using our established bioinformatics pipeline^13^, we quantified individual primer performance of our -vRNA TCS panel (**Fig. S1a-c**). Most primers exhibited strong virus- and strand-specificity, preferentially mapping to -vRNA templates rather than non-viral or +vRNA templates. Of the 331 primers, 293 generated ≥ 10^4^ -vRNA reads each (from 50 M sequencing throughput). To further reduce off-target priming, we implemented a slow “*in situ*” annealing strategy (**Fig. S1d**), which improved specific priming toward viral templates. Genome-wide, -vRNA TCS consistently and preferentially enriched SARS-CoV-2 antigenome over +vRNA (**Fig. S1e**), despite the ∼1000:1 +vRNA:-vRNA abundance imbalance (**Fig. 1a**). A key advantage of TCS platform is its flexibility in primer design, which allows the incorporation of multiple adjacent primers covering the overlapping genome regions. This maintains robust recovery of template variants and unexpected RNA species despite the inefficiencies of any individual primer. Overall, our -vRNA TCS method for SARS-CoV-2 offers an improved method to capture and analyze the CoV anti-genome.

### SARS-CoV-2 -vRNA has a distinct mutational landscape compared to +vRNA

Traditionally, -vRNA has been viewed as a direct template for +vRNA, implying that the strands mirror one another during infection. Here, we analyzed this claim using paired analysis of +vRNA TCS^13^ and -vRNA TCS from the same infected samples. Our results revealed clear divergence between mutational profiles of the two viral RNA strands. -vRNA showed a reduced overall error rate (0.81%) compared to +vRNA (0.96%) (**Fig. 2a**); these results reflect how errors on the -vRNA are amplified on +vRNA. However, examination of individual nucleotide mutations indicates more complexity (**Fig. 2b**). The -vRNA mutation rates of A, U, and C followed the same trends and had significantly lower error rates than the same nucleotides in +vRNA. However, G mutations were more abundant in -vRNA (0.25%) than +vRNA (0.15%), demonstrating that the error rate of individual nucleotides does not simply mirror the template strand.

**Figure 2.**
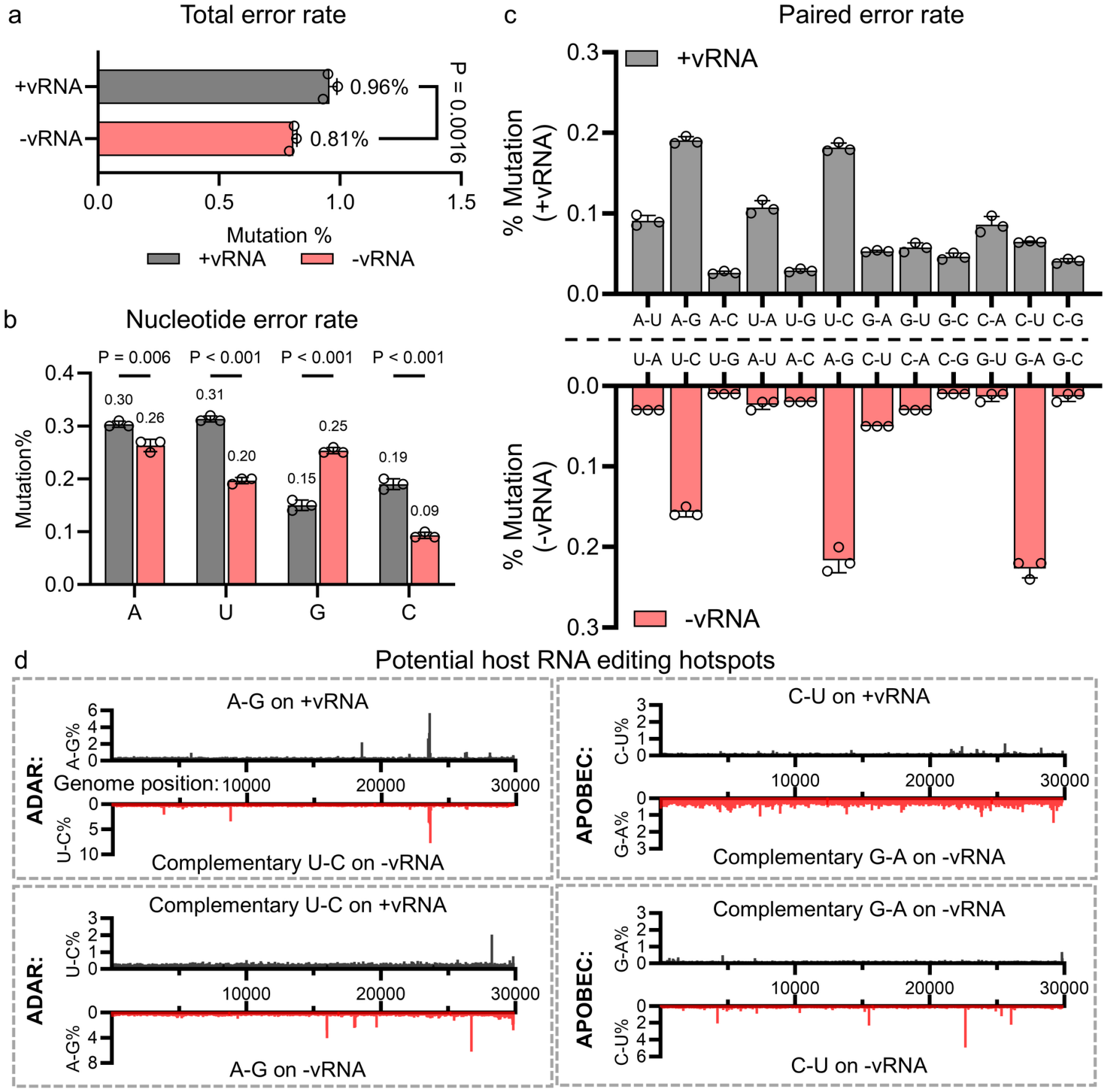
-vRNA and +vRNA show distinct mutation landscapes. (a) Total error rate from SARS-CoV-2 infected VE6 cells (MOI=0.01, 48 hpi) on +vRNA (grey bar) or -vRNA (red bar) showed difference in mutation rates between the two strands. (b) Individual nucleotide error rate for +vRNA (grey) compared to -vRNA (red) found increased G mutations on -vRNA versus lower A, U, and C mutations. (c) Paired error rate for +vRNA (top, grey) and -vRNA (bottom, red) found similar A-to-G **/** U-to-C mutations that are associated with ADAR, but divergent G-to-A mutations on each viral RNA strand. (d) Hotspot analysis of potential ADAR (left panels) and APOBEC3 (right panel) editing on +vRNA (grey) and -vRNA (red) demonstrated that + and -vRNA may be subjective to different host RNA editing loci.

Examining paired nucleotide mutations, both viral RNA strands display prominent and complementary A-to-G and U-to-C transitions (**Fig. 2C**). These transitions are consistent with host RNA modifying processes like ADAR-mediated editing, which deaminates adenosine to inosine on double stranded RNA resulting in an A-G/U-C shift^14^. In contrast, a pronounced G-to-A transition rate was observed only in -vRNA and absent in +vRNA. G-to-A transition corresponds to C-to-U changes that are linked to host editing from APOBEC activity^15^. Examining mutation hotspots, we found that -vRNA mutations do not simply recapitulate the complementary changes found on +vRNA (**Fig. 2d**). The frequency and distribution of errors between +vRNA and -vRNA indicate that mutations on each strand are not governed uniformly. Each viral RNA strand is under different pressures that may be mediated by viral mechanisms or host RNA-editing. Together, these results highlight that +vRNA and -vRNA fidelities are differentially regulated during virus replication.

### SARS-CoV-2 -vRNA serves as a template for sub-genomic mRNA

Generation of sub-genomic mRNA via discontinuous synthesis is a hallmark of CoV RNA replication and is initiated on -vRNA^1^. To examine genomic and sgmRNA on both the positive and negative strands of SARS-CoV-2 requires analysis of the TRS containing sequences. Building on our prior studies, detection of +vRNA sgmRNA ((+)sgmRNA) relies on bioinformatics to identify the 5’TRS-leader:body junctions^13^, which is sensitive to mapping algorithm, primer usage, and body-sequence composition. In contrast, -vRNA TCS enables direct detection of both linear full length antigenome and discontinuous sgmRNAs ((-)sgmRNA) using the same strand-specific 3’-5’ primers, as they each share the same 3’ anti-TRS-L ((-)TRS-L, **Fig. 3a, Fig. S2a**). The primers capturing the (-)TRS-L can be used in conjunction with whole genome -vRNA TCS or as a standalone method to specifically capture (-)TRS containing RNA from infection. Leveraging the (-)TRS-L targeted primers and -vRNA TCS methodology, we found that ∼50% of all (-)TRS containing reads correspond to full length antigenome; the remainder of -vRNA TRS containing reads were associated with (-)sgmRNA (**Fig. 3b)**. This 1:1 ratio of (-)sgmRNA to full length antigenome on -vRNA contrasts the results from +vRNA where the relative sgmRNA/genome ratio is ∼3.5:1. Together, these findings suggest that the synthesis of (-)sgmRNA and full length -vRNA are metered by distinct factors independent of +vRNA^16^.

**Figure 3.**
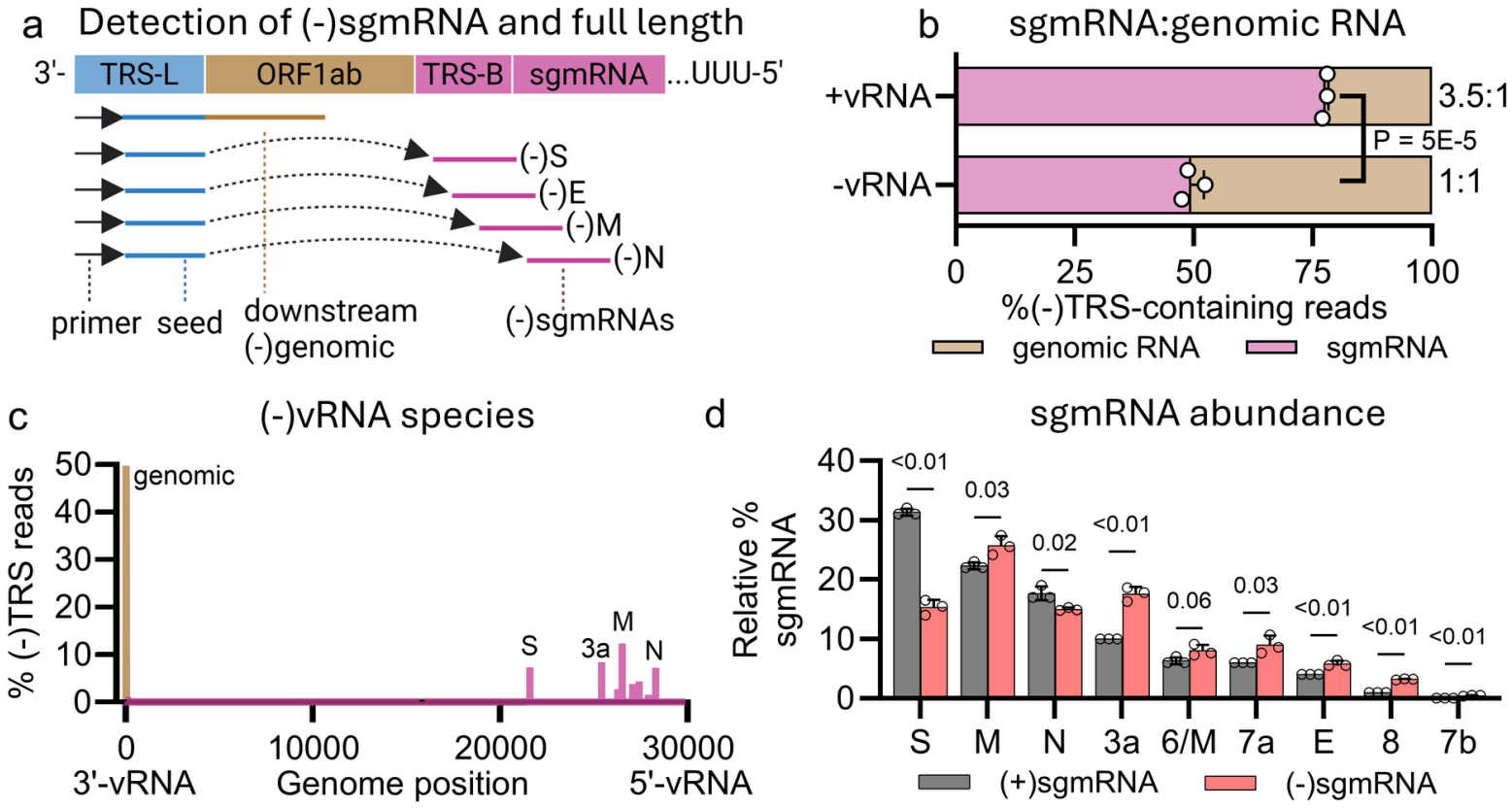
SARS-CoV-2 -vRNA contains direct templates for subgenomic mRNAs. (a) Schematic of TRS-specific sequencing (not to scale). The orientation of -vRNA 3’(-)TRS to the 5’ end (-) sgmRNA allows unbiased detection of all discontinued (-) sgmRNAs and linear full length antigenome with the same 3’-5’ primer(s) targeting the (-)TRS. Reads generated from the same primer(s) contain the (-)TRS seed sequence (blue), followed by either contiguous full length antigenome (brown) or TRS fused (-) sgmRNA (pink) sequences. (b) The relative ratios between full length genomic RNA (pink) and sgmRNAs (brown) were distinct for +vRNA and -vRNA. (c) Using -vRNA TCS direct (-)TRS detection, the approach concurrently captured both full length antigenome (brown) and all 9 canonical (-) sgmRNAs (pink). (d) Relative abundance of (+)sgmRNA (grey) and (-)sgmRNA (red) were distinct indicating independent regulation of each. Schematic in (a) is created with BioRender.

Examining the (-)sgmRNA species further, all nine expected canonical (-)sgmRNAs for SARS-CoV-2 were detected (**Fig. 3c**). These results confirm prior studies that discontinuous transcription occurs on -vRNA^1^; yet, the relative ratios of the sgmRNA are distinct between the two strands. We previously found that (+)sgmRNA favored the expression of structural proteins such as spike (S), nucleocapsid, and membrane (M)^13^ (**Fig. 3d**). However, for (-)sgmRNA, M and ORF3a were the most abundant species. In contrast, spike, the most abundant (+) sgmRNA at 30%, was only found to be ∼15% of (-)sgmRNA. These results indicate that differential regulation of sgmRNA transcription occurs on the two CoV RNA strands, providing further evidence that CoV -vRNA does not simply mirror the +vRNA outcomes.

In addition to expected sgmRNA, we also observed evidence of non-canonical sgmRNA on SARS-CoV-2 -vRNA. Approximately 1.3% of (-)TRS-containing reads did not map to canonical CoV sgmRNA. While these non-canonical sgmRNA represent a small fraction of total (-)TRS containing reads, they included multiple hotspots including a prominent NSP12 -vRNA sgmRNA species (**Fig. S2b**). Despite their low abundance, the distribution of these non-canonical -vRNA sgmRNAs is similar to non-canonical +vRNA sgmRNAs (**Fig. S2b**) and clusters at NSP3, NSP12, and other sub-genomic locations. Together, the data highlight low abundance expression of non-canonical sgmRNA during CoV infection that originated from -vRNA templates.

### NSP15 regulates SARS-CoV-2 RNA recombination on -vRNA

CoV NSP15, a viral endoribonuclease (EndoU), is a key SARS-CoV-2 factor for evasion of innate immunity^13,17,18^. Notably, our previous work also showed that a catalytically inactive NSP15 mutant (NSP15^H234A^) increased RNA recombination events compared to WT SARS-CoV-2 infection, driven by an abundance of deletions and microdeletions^13^. Here, we explored the same samples for RNA recombination on -vRNA following WT and NSP15^H234A^ infection. Examining the overall recombination junction frequency (JFreq: recombination events per 10^4^ viral reads) on -vRNA, we observed that the NSP15^H234A^ had reduced total recombination events compared to WT (**Fig. 4a**). While not statistically significant, this -vRNA observation contrasts the +vRNA results which found that NSP15^H234A^ significantly increases recombination frequency (**Fig. 4b**), while WT maintained similar recombination rates across strands (**Fig. 4a&b**). This result shows that NSP15 regulates recombination differently on each strand.

**Figure 4.**
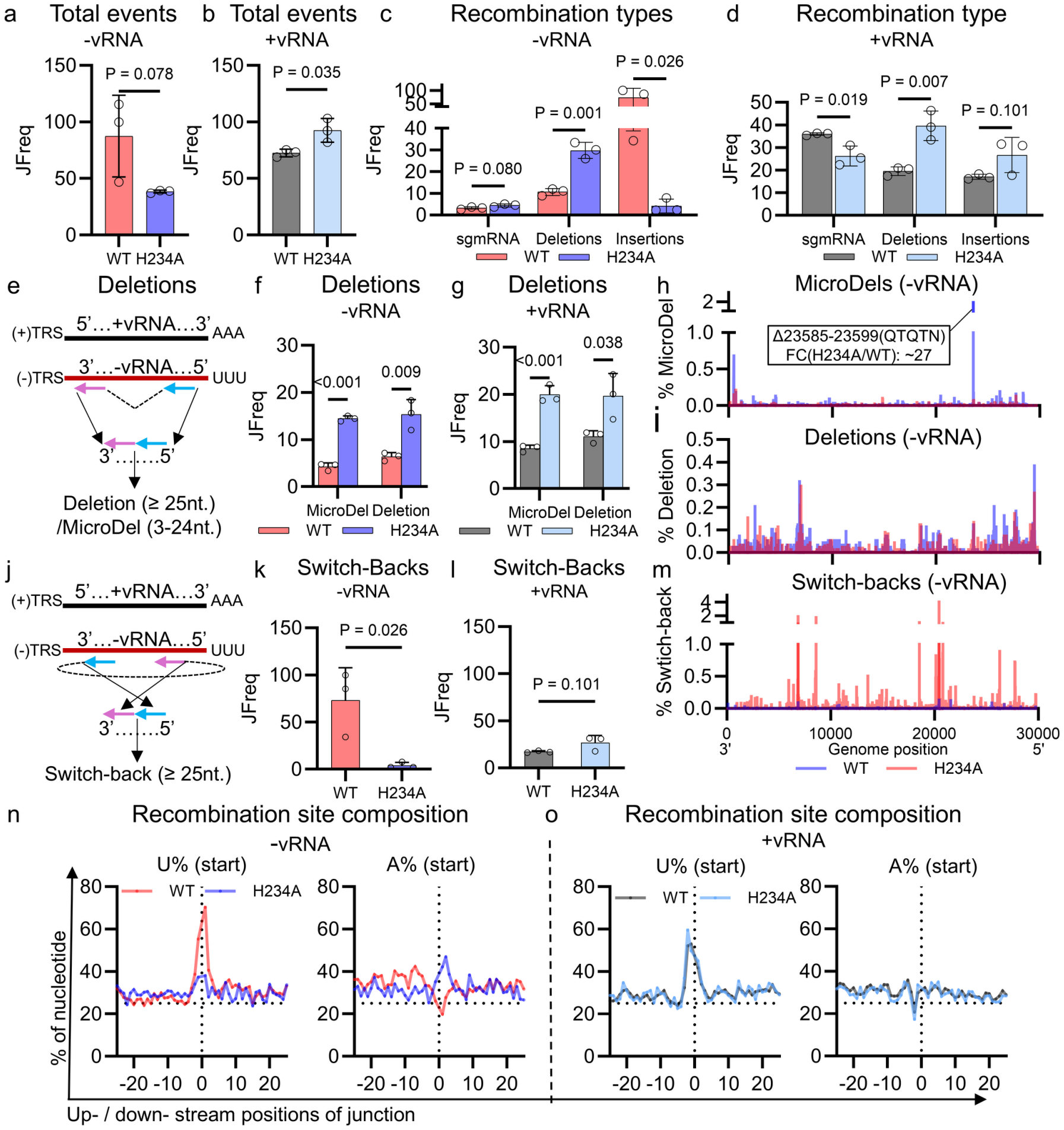
NSP15^H234A^ shapes RNA recombination dynamics on SARS-CoV-2 -vRNA. (a) Examination of total recombination events for WT (red) and NSP15^H234A^ (blue) on -vRNA showed reduced Junction frequency (JFreq: detected RNA recombination events per 10^4^ sequenced viral reads) for NSP15^H234A^. (b) WT (grey) and NSP15^H234A^ (light blue) on +vRNA showed increased total recombination JFreq for NSP15^H234A^. (c) -vRNA recombination types (sgmRNA, deletions, insertions) for WT (red) and NSP15^H234A^ (blue) showed increased deletion events but reduced insertions in NSP15^H234A^. (d) +vRNA recombination types of WT (grey) and NSP15^H234A^ (light blue) showed different trends with reduced sgmRNAs but increased deletions and insertions in NSP15^H234A^. (e) Schematic of deleterious recombination events on -vRNA which shows recombination between a 5’ sequences with an adjacent (MicroDel, 3-24nt) or distant (deletion, >25nt) 3’-sequence. (f-g) Microdeletions (MicroDel) and deletion frequency following WT (red/grey) and NSP15^H234A^ (blue/light blue) infection of Vero cells. NSP15^H234A^ increased the frequency of micro-deletion (3-24 nt) and long deletions (>25nt) on both (f) -vRNA and (g) +vRNA. (h-i) Genomic distribution of (h) micro-deletions and (i) deletions on -vRNA from NSP15^H234A^ (blue) and WT (red). Micro-deletion Δ23585-23599 (marked) accumulates ∼27-fold more in NSP15^H234A^ than WT. (j) Schematic of switch-back recombination on -vRNA, which recombines a 3’ sequence with an upstream 5’-sequence. (k-l) Switch-backs recombination following infection with WT (red/grey) or NSP15^H234A^ (blue/light blue) showed reduced switch-back recombination for NSP15^H234A^ on (k) -vRNA but only minimal impact on (g) +vRNA. (m) Hotspots of switch-back recombination across -vRNA genome for WT (red) and NSP15^H234A^ mutant (blue) with switch-backs largely absent on the mutant -vRNA. (n) Examination of -vRNA sequences at recombination start sites showed reduced selection for uridine (U) in NSP15^H234A^ (blue) infection compared to WT (red). NSP15^H234A^ also had a modest increase in adenosine (A) absent in WT (red). (o) Recombination start site sequences from +vRNA junctions show no impact of NSP15^H234A^ (light blue) on uridine or adenosine selection as compared to WT control (grey).

Examination of recombination types provided further insights into differences in + and - vRNA regulation. We further separated RNA recombination into three types: sgmRNAs, deletions, and insertions (**Fig. 4c&d**). Our prior study had found that NSP15^H234A^ resulted in a deficit in (+)sgmRNA compared to WT^13^. Interestingly in -vRNA, NSP15^H234A^ exhibited a modest increase in (-)sgmRNA abundance compared to WT (**Fig. 4c**). These results indicate that NSP15 activity does not impair initial formation of (-)sgmRNA but rather disrupts transcription of (+)sgmRNA from (-)sgmRNA. However, as stated earlier, (+)sgmRNAs can only be identified computationally through junction mapping. Therefore, to enable an unbiased comparison between +/-vRNA, we analyzed both with the same bioinformatic pipeline^19,20^ (**Fig 4c**) and found the resulting (-)sgmRNA profiles closely matched those obtained by direct molecular capture with -vRNA TCS (**Fig. S3**) with a modest increase of NSP15^H234A^ compared to WT (**Fig. S3a**). We also noted a shift in (-)sgmRNA composition between WT and NSP15^H234A^ with the N transcript abundance driving most of the increase in NSP15^H234A^ (-)sgmRNA followed by M and ORF7 (**Fig. S3b&c**). While the other (-)sgmRNA remained similar, (-)S transcript was slightly reduced in NSP15^H234A^. Overall, these findings highlight differential regulation of (+) and (-)sgmRNA species, demonstrating the importance of examining both CoV RNA strands following infection.

Examining the deletions on -vRNA, NSP15^H234A^ had increased deletion JFreq compared to WT (**Fig. 4c**), which is consistent with +vRNA deletions (**Fig. 4d**). We further separate deletions into short micro-deletions (3-24nt.) and longer deletions (≥25nt.), which are both 5’-3’ recombination events on template RNA (**Fig. 4e**). On both strands, WT and NSP15^H234A^ maintained a similar ratio of micro-deletions and deletions (**Fig. S4a**). On -vRNA, the NSP15 mutant had increased JFreq for both micro-deletions (3-24 nt.) and long deletions (≥ 25 nt.) compared to WT SARS-CoV-2 (**Fig. 4f**). These results mirror +vRNA (**Fig. 4g**), suggesting similar regulations of deletion events on both viral RNA strands. We subsequently explored loci of deletion/micro-deletions and found that they were unevenly distributed across -vRNA (**Fig. 4h&i, Fig. S4b&c**). In -vRNA, both WT and the NSP15^H234A^ infection produced an advantageous micro-deletion Δ23585-23599(QTQTN) in the spike protein (**Fig. 4h**). Prior work had shown that this micro-deletion disrupts spike cleavage and is rapidly selected for in Vero cell infections with SARS-CoV-2^21^. Here, we found that this micro-deletion is strongly enriched on -vRNA following NSP15^H234A^ infection (∼27-fold over WT) (**Fig. 4h**). On NSP15^H234A^ +vRNA, the same micro-deletion accumulates to ∼5-fold more than that on -vRNA (**Fig. S4d**). These results suggest that recombination on -vRNA may provide a template upon which to amplify mutations into +vRNA, potentially explaining the rapid accumulation of certain recombination events. These findings support a role for -vRNA mediated recombination and mutations as a driving force in CoV evolution and adaptation.

As NSP15^H234A^ increased both sgmRNA and deletions on -vRNA, insertions remain the primary driver of reduced overall recombination in NSP15^H234A^ on -vRNA (**Fig. 4a**). NSP15^H234A^ had a major reduction in -vRNA insertions compared to WT (**Fig. 4c**), which was the inverse of what was observed in +vRNA (**Fig. 4d**). We separated insertions into micro-insertion (3-24nt.) and long insertions (≥25nt.). Notably, nearly all insertions (>98%) observed in both strands were associated with long insertions (**Fig. S4e**). Among these long insertions, nearly all were found to be backward 3’ to 5’ insertion recombination (“switch-back”), that suggests polymerase backtracking^22^ (**Fig. 4j**). The NSP15^H234A^ -vRNA had an 18.3-fold reduction compared to WT in switch-back frequency (**Fig. 4k**). In contrast, switch-back events on +vRNA were less abundant than those found on -vRNA and show no significant difference between WT and NSP15^H234A^ (**Fig. 4l**). In WT infection, the eight most abundant -vRNA switch-back hotspots commonly localize near ORF junctions (**Fig. 4m, Fig. S4f**) and all feature U-rich or A/U-rich sequences (33-100% U and 67-100% A/U) (**Fig. S4g**). Their major reduction in the NSP15 mutant suggests that switch-back recombination on -vRNA may require NSP15 activity, consistent with NSP15’s preference for targeting A/U rich motifs^23,24^. Together, the results indicate that switch-back recombination events are differentially regulated by NSP15 activity on + and -vRNA.

### Loss of NSP15 activity changes recombination sequence motifs on -vRNA

We next evaluated if the loss of NSP15 activity changes the sequence composition flanking the recombination junctions. Our prior studies had found that on +vRNA, CoV recombination favors U-rich tracks immediately upstream and downstream of junctions^13^, while NSP15^H234A^ minimally affects such U-selection (**Fig. 4n**). In -vRNA, WT RNA recombination exhibited the same U-enriched, G/C-depleted pattern (**Fig 4n, Fig. S5**). However, in contrast to +vRNA, NSP15^H234A^ had a substantial loss of U-selection at its -vRNA recombination junctions (**Fig. 4o**), which is compensated by a moderate increase of A-selection (**Fig. 4n**). Remarkably, the results revealed strand-specific differences in nucleotide preference for recombination sites and suggests that NSP15 acts directly on SARS-CoV-2 antigenome to regulate viral recombination. Combined with the other recombination data, these results demonstrate that -vRNA is not merely a passive template for +vRNA recombination. Instead, SARS-CoV-2 -vRNA undergoes distinct recombination processes shaped by NSP15 activity. NSP15’s A/U preference specifically acts on -vRNA and subsequently propagates itself into +vRNA recombination products.

### SARS-CoV-2 -vRNA consistently cross-talks with +vRNA

In addition to recombination events that occurred on the same strand of -vRNA, we also examined inter-strand recombination events (fusion) between -vRNA and +vRNA (**Fig. S6**). The 1000:1 +vRNA:-vRNA ratio (**Fig. 1a**) makes it challenging for conventional methods to detect inter-strand fusion events. Our -vRNA TCS approach enriches -vRNA reads and allows for capturing the 5’-vRNA to 3’+vRNA fusion events (**Fig. S6a**). With WT infections, there are ∼4-fold more fusion events (JFreq: ∼40) than deletions (JFreq: 10) (**Fig. S6b**), suggesting consistent template switching between +vRNA and -vRNA during replication. Compared to WT, NSP15^H234A^ had moderately increased fusion abundance (**Fig. S6b**), although the genomic distribution remains similar to WT (**Fig. S6c**). With WT infections, fusions are enriched at four genomic locations (**Fig. S6d**), with the most abundant event (-vRNA 5’UTR fuses to +vRNA ORF10/3’UTR) representing ∼20% local -vRNA depth. NSP15^H234A^ further increased a specific fusion event (-vRNA:NSP14/15 to +vRNA:NSP3) by ∼3-fold compared to WT (**Fig. S6d**). Unlike the U-selection of *in cis* -vRNA recombination junctions (**Fig. 4n**), the -vRNA:+vRNA fusion junctions do not show clear nucleotide preference (**Fig. S6e**), and the composition reflects the overall genomic nucleotide distribution. These data suggest that -vRNA frequently engages +vRNA through fusion events, and NSP15 activity may modulate the formation of specific regional fusions.

### 3’OH-seq demonstrates that NSP15 preferentially cleaves SARS-CoV-2 -vRNA

Using -vRNA TCS, RNA recombination analysis suggests that SARS-CoV-2 NSP15 may differentially target and regulate -vRNA. To determine whether NSP15’s endoribonuclease activity exhibits strand specificity, we develop a novel sequencing method, “3’OH-seq”, which captures RNA molecules at their free 3’hydroxyl ends. The method uses a 5’rApp / 3’NH_2_ RNA linker that ligates exclusively to the free 3’OH terminus of RNA (**Fig. 5a**). Using the known linker as a defined seed sequence, 3’OH-seq precisely maps the nucleotide position of each accessible 3’OH site from input RNAs. Comparing WT and NSP15^H234A^ infection, we found comparable overall abundance and similar distributions of 3’OH sites on +vRNA across the genome (**Fig. 5b&c**). We found that +vRNA 3’OH signals peaked towards the +vRNA 3’-poly(A) tail, reflecting natural RNA termini (**Fig. 5b**). For +vRNA, poly(A) tail accounts for 46-49% of 3’OH signals with both WT and NSP15^H234A^ infection (**Fig. S7a**). For -vRNA, WT displayed broadly dispersed 3’OH signal across the genome including a major peak at the -vRNA 3’TRS terminus (**Fig. 5b**). Compared to +vRNA, WT -vRNA has a ∼114 fold lower abundance in 3’OH signal, which is consistent with expected +vRNA to -vRNA ratio during SARS-CoV-2 infection. Importantly, in -vRNA NSP15^H234A^ caused a profound reduction in 3’OH signal (**Fig. 5b&c**). With the exception of the -vRNA 3’TRS, NSP15^H234A^ lacked detectable 3’OH sites at most genomic positions (**Fig. 5b**). NSP15^H234A^ exhibited a 10-fold decrease in overall 3’OH signals in -vRNA relative to WT (**Fig. 5c**). For WT -vRNA, the last two nucleotides (nt.) of 3’TRS (natural 3’) accounted for 10% of 3’OH signals, while NSP15^H234A^ -vRNA had 30% of signals at the last two nt. (**Fig. S7b**). Comparing the distribution of signal abundance, NSP15^H234A^ had more genomic sites with no 3’OH signals in -vRNA, whereas +vRNA showed no difference between WT and NSP15^H234A^ (**Fig. S7c&d**). These data suggest that NSP15 preferentially cleaves SARS-CoV-2 -vRNA to generate free 3’OH ends.

**Figure 5.**
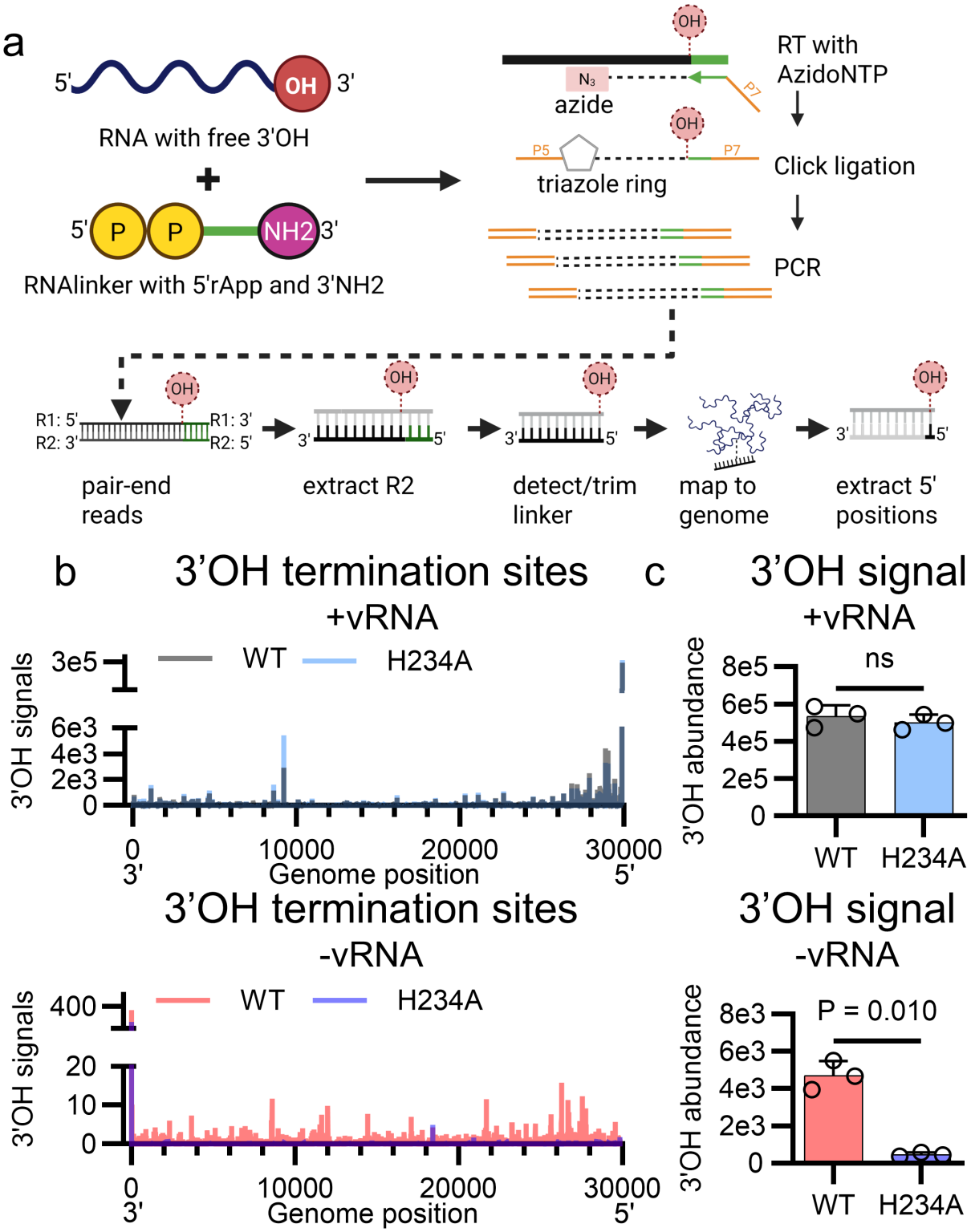
3’OH-seq reveals SARS-CoV-2 NSP15 preferentially cleaves -vRNA. (a) Schematic of 3’-hydroxyl sequencing (3’OH-seq): A 5’rApp microRNA with a 3’-NH_2_ linker attaches to free 3’OH on RNA through 5’-adenylation modification. After ClickSeq, the known RNA linker sequence in R2 reads enables precise mapping of natural RNA 3’ ends. (b) Genome-wide distribution of 3’OH termination sites for WT (grey/red) and NSP15^H234A^ (light blue, blue) across +vRNA and -vRNA (normalize to 1M viral reads). Results show that +vRNA has minimal variation between WT and NSP15^H234A^, whereas -vRNA exhibits loss of 3’OH signals in NSP15^H234A^. (c) Overall, 3’OH signals for termination sites on +vRNA and -vRNA from WT (grey/red) and NSP15^H234A^ (light blue/blue) (normalized to 1M viral reads). NSP15^H234A^ has a pronounced reduction in -vRNA cleavage sites, while +vRNA remains unaffected. 3’OH signals originated from natural 3’-termini of +vRNA poly(A) and -vRNA anti-TRS are excluded as they represent expected natural RNA termination than rather than cleavage. Schematic in (a) is created with BioRender.

### +vRNA 3’poly(A) and -vRNA 5’poly(U) are shaped by distinct processes

3’OH-seq and TCS platforms provide sequence resolution to understand the 5’ and 3’ terminal structures of both viral RNA strands. For +vRNA, our prior studies demonstrated that TCS can capture the authentic 5’ end of CoV leader sequence and detected variations at 5’ end across early SARS-CoV-2 variants^11^. However, the 3’ polyA tail on +vRNA had not been fully resolved for SARS-CoV-2. Prior studies used head-to-tail ligation of viral RNAs and showed that the polyA tail length of other CoVs varied across timepoint^25^. Here, we used 3’OH-seq to map natural 3’ termini of +vRNA and quantified poly(A) tail lengths from SARS-CoV-2 infected Vero monolayers and sucrose cushion purified virions (**Fig. 6a**). In cell lysates, which contain both full length genome and sgmRNAs, poly(A) tails displayed a bimodal distribution, with peaks between 25-30 nt. and 50-55 nt. 48 hours post SARS-CoV-2 infection (**Fig. 6b**). The longest viral poly(A) tails reached more than 100 nt. which is substantially broader than the expectations derived from prior studies. Importantly, purified virions, which do not package sgmRNA, had polyA tails that peaked in the longer 50-55 nt. range (**Fig. 6c**). The shorter, 25-30 nt. peak was largely absent and suggests sgmRNA may harbor shorter poly(A) tails compared to packaged genomic RNA. These results are consistent with prior studies suggesting CoV RNA species possess different poly(A) tail lengths^26^. Notably, we found that loss of NSP15 activity did not alter the poly(A) tail length on +vRNA (**Fig. 6b&c**). Together, our studies demonstrate dynamic poly(A) tail lengths during infection, with longer tail length potentially associated with genome packaging mechanisms.

**Figure 6.**
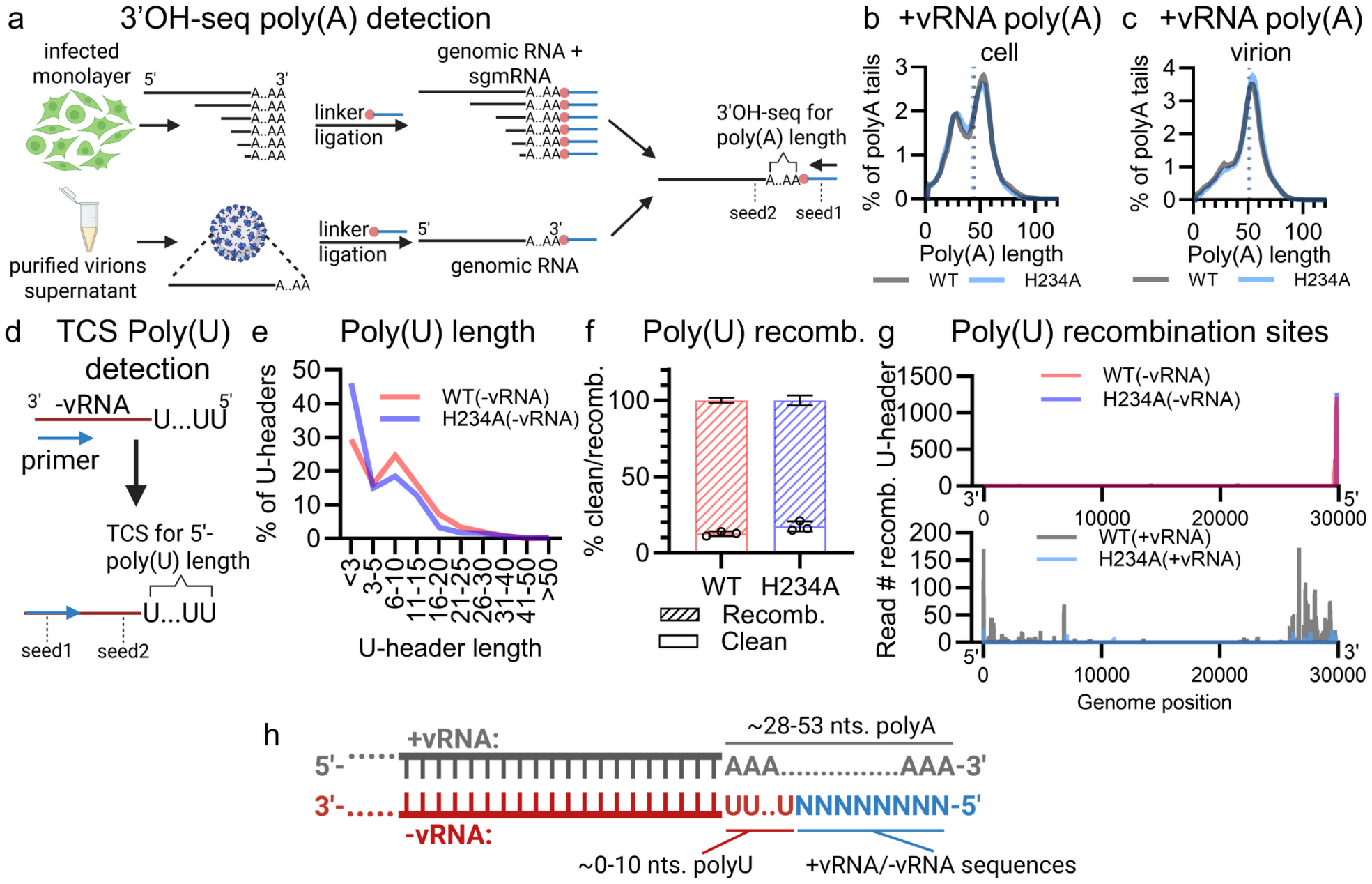
+vRNA 3’poly(A) tail and -vRNA 5’poly(U) header undergo distinct regulation. (a) Schematic of using 3’OH-seq to measure the poly(A) tail length on +vRNA. Cell lysate (genomic and sgmRNA) and virion (genomic RNA only) are subjected to 3’OH-seq and detected by “seed 1” in the primer sequence and “seed 2” in the +vRNA sequence upstream of the poly(A) tail. (b) Analysis of cell lysate RNA from WT (grey) and NSP15^H234A^ (light blue) shows +vRNA poly(A) tails formed two major populations of ∼ 53 nucleotides and ∼28 nucleotides (dashed lines: median of WT and NSP15^H234A^). (c) RNA from purified WT (grey) and NSP15^H234A^ (light blue) virions shows that packaged genomes exhibit a single, dominant poly(A) population of ∼53 nucleotides. (dashed line: median of WT and NSP15^H234A^). (d) Schematic using -vRNA TCS to capture 5’poly(U) header. Following -vRNA TCS, reads are detected by “seed 1” in the primer sequence and “seed 2” in the -vRNA sequence immediately downstream of poly(U) header. (e) Histogram of poly(U) length shows that NSP15^H234A^ (blue) produced a larger fraction of -vRNA without polyU (< 3U) compared to WT (red). (f) Both WT (red) and NSP15^H234A^ (blue) -vRNA 5′ ends contain abundant recombinant sequences beyond poly(U) (hashed) instead of clean polyU ends (white). (g) Poly(U) recombination events can be mapped to viral sequences on -vRNA (top) and +vRNA (bottom). (h) Schematic of +vRNA 3’- and -vRNA 5’ terminal sequence architectures. Schematics in (a), (d) and (h) are created with BioRender.

It was unclear from prior studies whether SARS-CoV-2 -vRNA 3’ possesses any poly(A)-like structures. Here, we examined 3’OH-seq reads that contained the 3’ anti-leader sequence and found that 94% of -vRNA 3’ termini simply ended with the 3’ leader sequence (**Fig. S8a&b**). Among the <6% of reads that extend beyond the anti-leader sequence, none contained poly(A) or viral sequence extensions downstream (**Fig. S8b**). We also noted no difference in the 3’ termination sequences between WT and NSP15^H234A^(**Fig. S8b**). Together, the results confirm that SARS-CoV-2 -vRNA did not contain 3’-poly(A) tail.

We next examined the 5’ end of -vRNA using -vRNA TCS. An early study used head to tail ligation and molecular tools to establish that bovine coronavirus had a 5’ poly(U) header on -vRNA were 9-26 nucleotide^25^. Here, we provide further examination on the -vRNA 5’-header by using -vRNA TCS and additional primers positioned downstream of the 5’ poly(U) headers (**Fig. 6d**). Our findings revealed that the -vRNA 5’-poly(U) header does not mirror +vRNA 3’-poly(A) tail. We found that most SARS-CoV-2 -vRNA poly(U) headers were shorter than 30nts, thus not matching the +vRNA polyA tail (**Fig. 6e, Fig. S8c**). In fact, a substantial fraction contained no meaningful poly(U) header (< 3 nts of U) with ∼30% in WT and 45% in NSP15^H234A^ (**Fig 6e**). These findings indicate that -vRNA poly(U) headers are generated through processes distinct from +vRNA poly(A) tails.

Perhaps more importantly, only a small subset of the poly(U) reads terminated with terminal 5’ U residues (13-17%) (**Fig. 6f**). Instead, the majority of the -vRNA 5’ ends contained recombinant sequence beyond poly(U) header (**Fig. 6f**). Among these recombinant sequences, 66-84% are nucleotide sequences too short to map confidently (<25 nt.); however, the longer reads mapped to either -vRNA or +vRNA sequence (**Fig. S8d**). For WT, we found ∼19% of recombinant sequence attached to the poly(U) headers mapped to a single -vRNA hotspot (3’ downstream of poly(U) header) (**Fig. 6g**). Another ∼12% recombinant poly(U) headers mapped to several locations on the 3’ and 5’ regions of +vRNA, clustered between nt. 1-1000 and >26000 nt (**Fig. 6g**). Compared to WT, NSP15^H234A^ had reduced frequency of recombining poly(U) headers with viral sequences (**Fig. S8d**). NSP15^H234A^ showed a moderate reduction of -vRNA to poly(U) recombination (**Fig. S8e**) and may correspond to the reduction of switch-backs for NSP15^H234A^ (**Fig. 4k&l**). NSP15^H234A^ also showed a substantial reduction in +vRNA to poly(U) recombination (**Fig. S8f**). These data suggest that NSP15 activity may be linked to -vRNA 5’-header processing, especially +vRNA/poly(U) recombination events. Together, these results reveal that the polyU header on -vRNA 5’-end lack “clean polyU ends” as originally postulated. Instead, >80% of polyU -vRNA reads incorporate recombination on their termination sites, resulting in “dirty ends” (**Fig. 6h**). This novel regulation has potential to inform key aspects of both CoV RNA transcription and evasion of innate immune recognition.

### The -vRNA TCS platform can be broadly adapted to profile antigenomes of other viruses

All +ssRNA viruses produce -vRNA intermediates, but similar to CoVs, conventional approaches have limited capacities to analyze the lower abundance viral RNA species. To expand the utility of -vRNA TCS beyond SARS-CoV-2, we extended the TCS approach to explore the antigenomes of flavivirus and alphavirus family members. Analyzing RNA from Vero cells infected with West Nile Virus (WNV) or Chikungunya virus (CHIKV), conventional random primed sequencing recovered only a baseline level of -vRNA (1% reads for WNV and 0.09% for CHIKV), although +vRNA accumulated to high amount (48% and 42% respectively, **Fig. 7a&d**). We subsequently generated TCS panels for WNV and CHIKV -vRNA. Using -vRNA TCS for the same samples achieved ∼82% of reads mapping to WNV -vRNA (**Fig. 7b**) and ∼21% of reads mapping to CHIKV -vRNA (**Fig. 7e**). This represents ∼80-245-fold enrichment of -vRNA over random primed methods. Across both viruses, -vRNA TCS consistently outputs ∼100-1000-fold better genomic coverage than that of random primed method from the same RNA (**Fig. 7c&f**). Importantly, -vRNA TCS maintained very low false-positive rates from mock infections (**Fig. S9**), far below the expected background for NGS based approaches^27^. These results enable high-resolution profiling of both WNV and CHIKV antigenomic RNAs.

**Figure 7.**
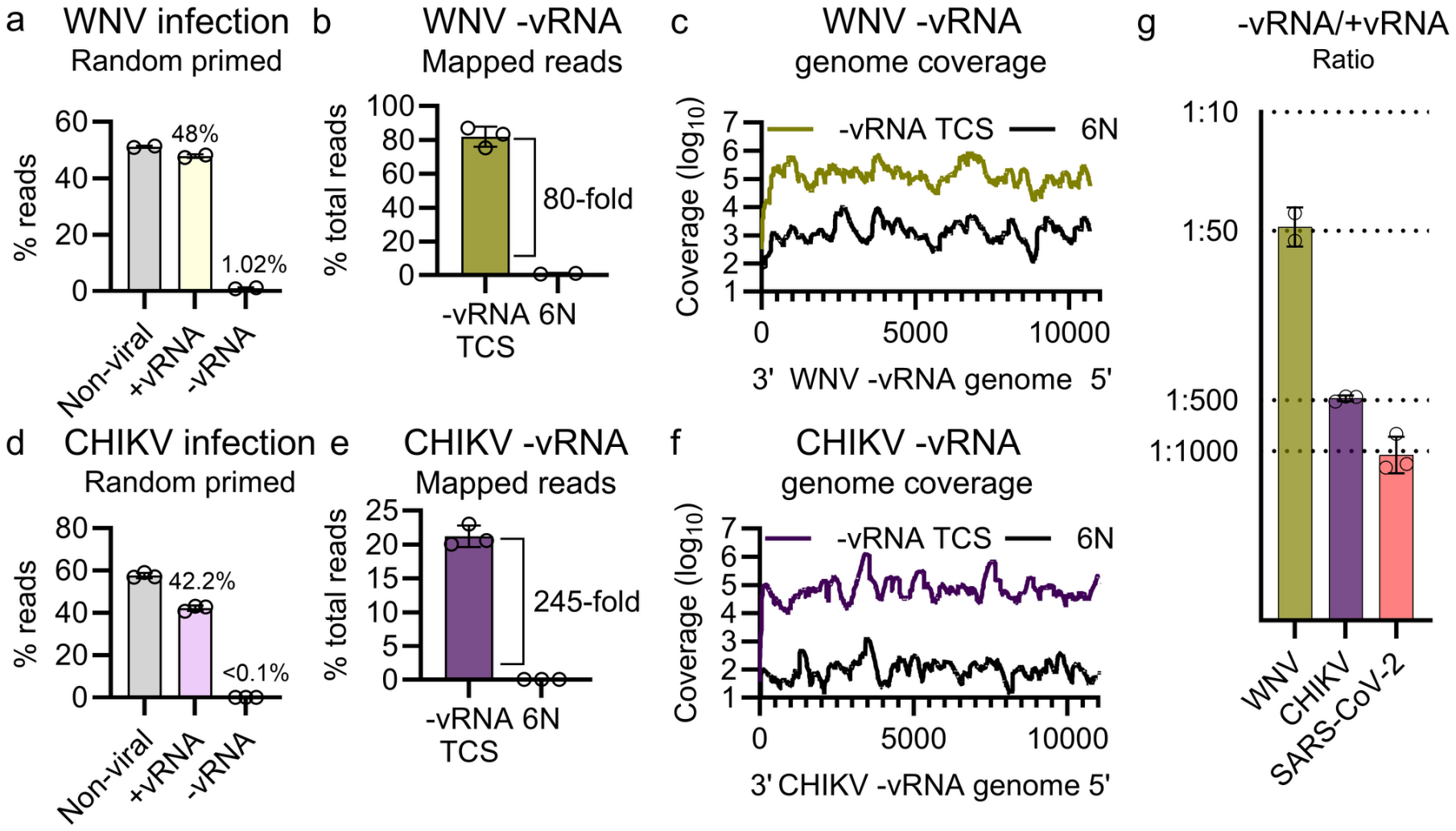
-vRNA TCS offers an adaptable platform for profiling antigenome of other viruses. (a) West Nile virus (WNV) infected Vero cell sequenced with conventional random primed approach captures RNAs that map to host (grey), +vRNA (yellow), and -vRNA (olive). (b) The same RNA samples in (a) were sequenced with WNV specific -vRNA TCS (olive) and random primed sequencing (6N, black). -vRNA TCS showed 80-fold improvement in capturing WNV -vRNA. (c) WNV -vRNA coverage by -vRNA TCS (olive) and random primers (6N, black) across the WNV antigenome. (d) Chikungunya virus (CHIKV) infected Vero cell sequenced with conventional random primed approach captures RNAs that map to host (grey), +vRNA (pink), and -vRNA (purple). (e) The same RNA samples in (d) were sequenced by CHIKV specific -vRNA TCS (purple) and random primed sequencing (6N, black). -vRNA TCS showed 245-fold improvement in capturing CHIKV -vRNA. (f) CHIKV -vRNA coverage by -vRNA TCS (purple) and random primers (6N, black) across the CHIKV antigenome. (g) Using random primed sequencing data, the -vRNA to +vRNA ratio demonstrates significant variation across the flaviviruses (WNV), alphaviruses (CHIKV), and coronaviruses (SARS-CoV-2). Results suggest each family has differential regulation of their antigenome and -vRNA TCS can be utilized to define these mechanisms.

Our results from SARS-CoV-2, WNV, and CHIKV also demonstrate the dynamic and variable nature of antigenome across different viral families. Random primed sequencing data shows distinction in -vRNA abundance across these three viral families. For SARS-CoV-2, the ratio of +vRNA reads to -vRNA is ∼1000 to 1 while WNV and CHIKV respectively produced 20 and 2-fold more -vRNA relative to their +vRNA (**Fig. 7g**). These data argue that each viral family employs different mechanisms to regulate its antigenome resulting in different +/-vRNA ratios. Together, the data highlight the importance of studying the mechanisms that govern the antigenome across viral families.

## Discussion

The combination of -vRNA TCS and 3’OH sequencing platforms provides the opportunity to fully interrogate the viral antigenome with both sequencing depth and an unbiased approach. Here, we show that -vRNA TCS captures the full antigenome for coronavirus, flavivirus, and alphavirus families with robust genomic coverage (**Fig. 1**, **Fig. 7**). While -vRNA can be captured with conventional random-primed NGS using brute force (massive parallel sequencing), the 100-1000-fold -vRNA TCS improvement as well as uniform coverage across the viral genomes highlight the advantage of our approaches. In addition, the 3’ to 5’ sequencing of -vRNA TCS enables discoveries unbiased by prior knowledge, such as the mapping of viral recombination events, and captures unexpected -vRNA features. Using SARS-CoV-2 as a model, we found that -vRNA harbors unique patterns of mutation (**Fig. 2**), sgmRNA production (**Fig. 3**) and RNA recombination (**Fig. 4**). Similarly, 3’OH sequencing allows resolution of the 3’ ends. We discovered that CoV +vRNA possesses different poly(A) tail lengths that do not template from the short, recombinant poly(U) header of vRNA (**Fig. 6**). Together, both -vRNA TCS and 3’OH sequencing offer complimentary approaches to interrogate viral antigenomes and explore the mechanisms that regulate their replications. The advent of these approaches offers a new virology landscape to explore, and the results may impact our understanding of viral evolution as well as provide novel avenues for therapeutic treatment.

The prevailing model of CoV replication views -vRNA primarily as a transient replication intermediate that mirrors +vRNA^1^, exists in a dsRNA “replicative form” with +vRNA^2,28^, and is sequestered within membrane-bound replication organelles^29^. Our results refine this view by showing that -vRNA exhibits distinct properties that are not reflected in +vRNAs. We identified the discordance between the two strands of viral RNA in mutation frequencies and mutation hotspots (**Fig. 2**), the relative ratios of sgmRNA species (**Fig. 3**), and occurrence of switch-back recombination events (**Fig. 4k**). These findings highlight that while CoV -vRNA functions as a template, the information encoded within the antigenome is not transferred uniformly into progeny +vRNAs. Instead, specific features may be selectively amplified or bottlenecked during the infection cycles. For example, we observed a micro-deletion (Δ23585-23599) in both + and -vRNA (**Fig. S4d**) that disrupts spike processing, attenuates SARS-CoV-2, and is consistently amplified in Vero cells ^21,30–32^. While we observed a higher abundance on +vRNA (∼10%), its presence on -vRNA (2%) argued that this micro-deletion is selectively amplified early in the replication cycle; in addition, this micro-deletion may occur initially on -vRNA, potentially driving its rapid selection and emergence. In contrast, increased G-A mutations (**Fig. 2c**) and switch-back recombination (**Fig. 4k**) on -vRNA were bottlenecked and not consistently transferred to +vRNA. The molecular basis for these processes requires further examination, but variations on -vRNA may shape viral adaptation and evolution.

More broadly, strand-specific mutation, transcription, and recombination landscapes indicate that -vRNA has regulatory mechanism distinct from +vRNA. The data imply that -vRNA is not always maintained as a static duplex partner of +vRNA but may become differentially exposed to viral and host factors. One example of viral strand-specific regulation is governed by CoV NSP15. Prior studies had identified CoV NSP15 as a key host immune antagonist that cleaves viral RNA and prevents host immune recognition^17,33–36^. Our earlier work also linked NSP15 activity to the control of RNA recombination^13^ and other studies have indicated that NSP15 is necessary for acquisition of insertion mutations^37^. Here, we demonstrate that SARS-CoV-2 NSP15 endonuclease activity preferentially targets -vRNA with catalytic inactivation leading to pronounced reduction in 3’-OH terminations (**Fig. 3c&d**) and U-rich recombination events (**Fig. 4n**). Importantly, the corresponding measures on +vRNA were unaffected. These observations demonstrate that viral proteins such as NSP15 may differentially target the antigenome, further underscoring the importance of directly interrogating -vRNA landscape during infection. Consistent with this idea, distinct editing patterns were observed between two strands (**Fig. 2d**), suggesting differential accessibility of host RNA-modifying enzymes. Future studies will be required to determine when and where -vRNA become accessible for these processes and how this regulation contributes to viral replication and evolution.

The need for specialized regulation of -vRNA is apparent, given the unique vulnerability of -vRNA to host immune recognition. Unlike +vRNA, which is extensively coated by nucleocapsid protein and contains defined mechanisms to facilitate immune evasion^38–43^, -vRNA is inherently long, complementary, and therefore prone to dsRNA formation^44^. In addition, CoV -vRNA harbors a 5’ poly(U) header, a potential major trigger of innate immunity RNA sensors^45^. These traits suggest -vRNA may require mechanisms to limit exposure to innate immune responses during infection^46^. Our characterization of -vRNA 5’ terminus provides a potential clue to such regulation. In contrast to the homogeneous poly(A) tails of +vRNA (**Fig. 6b&c**), 5’ ends of -vRNA were unexpectedly heterogeneous, typically containing a short poly(U) header (**Fig. 6e**) that is accompanied by 5’ recombinant viral sequences (**Fig. 6f&g**). This architecture argues against a simple mirror-image between +vRNA 3’ and -vRNA 5’ ends. Instead, this shortened poly(U) header with additional 5’ flanking sequences may represent a novel mechanism for reducing exposure of extended U-rich RNA motifs recognized by host sensor such as RIG-I^47,48^. Our data further imply that NSP15 activity shields -vRNA. Consistent with studies showing loss of NSP15 activity induces robust type I interferon responses^13,17,23,49,50^, our data linked NSP15 inactivation to reduced cleavage specifically on -vRNA (**Fig. 5c**), increased -vRNA deletions (**Fig. 4f**), reduced -vRNA switch-backs (**Fig. 4k**) and loss of polyU recombination (**Fig. S8e-h**). These results suggest that CoVs utilizes NSP15 activity to remodel and regulate -vRNA thus limiting the exposure of immunostimulatory -vRNA species. Together, our data further provide evidence that regulation of -vRNA is an integral component of coronavirus host-evasion strategies.

Examination of CoV -vRNA species also provides insight into the mechanisms governing CoV discontinuous transcription^6,22^. The proposed model suggested that each template can simultaneously generate both the full length antigenome and the complete nested set of (-)sgmRNA^1^, predicting a 7:1 – 9:1 excess of (-)sgmRNA over full length antigenome. However, our direct and concurrent quantification of full length antigenome and (-)sgmRNAs revealed a ∼1:1 molar ratio (**Fig. 3b&c**). This result suggests that each replication event may be selected towards synthesizing of either a full length antigenome or a single (-)sgmRNA species, rather than the entire repertoire of -vRNA transcripts. These data also imply limiting factors in antigenome transcription, potentially linked to polymerase engagement, template-switching dynamics, or the architecture of the membrane-associated replication complexes^16^. Further investigation will be required to determine how these factors coordinate the balance between genomic and subgenomic RNA synthesis during the course of infection.

Examination of CoV -vRNA also revealed novel genomic-antigenomic RNA interactions that may inform models of viral RNA replication and transcription. Our work identified four major hotspots for -vRNA to +vRNA fusions that constituted ∼30% of all detected fusion events (**Fig. S6e&f).** These hotspots were concentrated near genomic termini and within NSP3 and NSP14/15, suggesting that fusion formation is not randomly distributed. Together with the heterogeneous -vRNA poly(U) headers that recombine with +vRNA sequences (**Fig. 6g**), these results suggest that template switching between the two strands may occur consistently during replication. These interactions could represent functional intermediates in CoV RNA synthesis or may reflect a conserved feature of viral RNA across the CoV family. These findings highlight the value of specific antigenomic sequencing and establish -vRNA TCS as a platform for refining models of CoV replication and transcription.

Together, the work establishes -vRNA TCS and 3’OH sequencing as complementary platforms for unbiased, high-resolution interrogation of viral antigenomes. Our results demonstrate the utility of this platform across three viral families and uncover previously inaccessible features of coronavirus RNA biology. Our findings reveal that CoV antigenome is not merely a passive intermediate in replication, but a dynamic and independently regulated entity, characterized by distinct patterns of mutation, transcription, recombination and terminal RNA processing. Our work casts -vRNA as a previously underappreciated substrate of viral and host regulatory mechanism. With implications for viral evolution and identifying novel mechanistic targets for therapeutics, -vRNA TCS and 3’OH offers a unique and critical framework to examine, understand, and leverage insights from viral antigenomes.

## Methods

### Cell and virus

#### SARS-CoV-2

SARS-CoV-2 WT virus and NSP15^H234A^ mutant virus were generated previously^13^. Both were generated based on the USA-WA1/2020 sequence provided by the World Reference Center for Emerging Viruses and Arboviruses. Vero E6 cells were grown in high glucose Dulbecco modified Eagle medium (DMEM; Gibco) supplemented with 10% fetal bovine serum (FBS) (HyClone) and 1% antibiotic-antimycotic (Gibco). Cells were maintained at 37 °C in a humidified incubator with 5% CO_2_. *In vitro* infection of Vero E6 cells was performed as previously described^13^, with MOI of 0.01 in T-175 flasks. Both supernatant and monolayered cells were harvested at 48HPI after washing. Supernatant was subsequently clarified and virus particles were pelleted by ultracentrifugation with previously established methods^21^. Viral RNA extracted from cell lysate or pelleted particles with Quick-RNA Miniprep (Zymo).

#### West Nile virus

Vero cells (Vero CCL-81; ATCC) were mock-infected or infected with West Nile virus (WNV-TX; GenBank accession number: DQ176637.1) at a multiplicity of infection (MOI) of 1. Infection was carried out for 1 h at 37°C in a humidified atmosphere containing 5% CO₂. Following incubation, the inoculum was removed, and the cells were washed three times with 1× phosphate-buffered saline (PBS) to remove unbound viral particles. Fresh Eagle’s minimum essential medium (EMEM; Gibco #11965-092) supplemented with 10% fetal bovine serum and 1% penicillin-streptomycin was then added. Cells were incubated for an additional 48 h before harvesting for total RNA extraction using TRIzol reagent.

#### Chikungunya virus

CHIKV strain 181/25 was generously provided by Dr. Matthew Collins (Emory University). Vero E6 cells were obtained from ATCC, and were cultured in DMEM (Corning) supplemented with 10% fetal bovine serum (R & D Systems), 1% antibiotic solution (100 U/mL penicillin, 100 µg/mL streptomycin; Sigma Aldrich), and 1% non-essential amino acids (Corning). They were tested for mycoplasma contamination and were authenticated by visual observations of cell morphology. Vero E6 cells were infected with CHIKV strain 181/25 at an MOI of 1, and infection was harvested 24 HPI, when the cells showed cytopathic effect. Cells were washed once with PBS, followed by lysis with TRIzol (ThermoFisher Scientific). Prior to washing the cells, an aliquot of supernatant was removed for extracellular virus tittering by plaque assay. Plaque assays were performed in Vero E6 cells using a minimum essential medium (MEM, Gibco) with an overlay containing 1.0% carboxymethylcellulose (CMC). RNA was extracted from cell lysate with standard TRIzol reagent extraction protocol (Invitrogen).

### Random-primed ClickSeq

To provide an unbiased cellular RNA composition during SARS-CoV-2, WNV, and CHIKV infection, total cellular RNA from infected lysate is sequenced with random-primed ClickSeq with standard protocol^10,51^ and a 1:35 Azido-ddNTP:dNTP ratio. After reverse transcription (RT), click-ligation, PCR, and gel selection (200-550 bps), libraries are sequenced with illlumina or ElementBio flow cells depending on availability.

### Whole genome antigenomic RNA Tiled-ClickSeq (-vRNA TCS)

SARS-CoV-2 -vRNA TCS primer pool is created by IDT oPool with an equal molar ratio pool of 331 reverse primers consisting of a partial illumina P5 primer, a 4N spacer, and 20-25 nts. oligos mapping to genomic regions of SARS-CoV-2 -vRNA. RT synthesis mix consists of 1000 ng of total cellular RNA from infected VE6 cells, 1 µL of Azido-ddNTP:dNTP (molar ratio 1:35), and primer pool at 1 pmol. A slow “*in-situ*” annealing is implemented by heating the above mix at 95 °C for 1 min, followed by slow cooling from 65 °C to 50 °C at a rate of -1 °C/s and holding at 50 °C while adding enzyme mix (Invitrogen Superscript III). First strand synthesis is 30 min at 50 °C. This is followed by standard ClickSeq purification, ligation, PCR amplification^11^. Gel-selected (300-600 bps) libraries are purified and sequenced with ElementBio or illumina with ≥ 250 bps R1 and ≥ 50 bps R2.

WNV and CHIKV -vRNA TCS primer pools were created with the same rationale, which comprised of 176 and 185 primers respectively (**Extended data 1**). -vRNA TCS libraries are constructed with the same method described above.

### (-)TRS-specific sequencing

3 (-)TRS-specific primers (**Extended data 1**) are designed to be located > 25 nts. downstream of 3’(-)TRS-L:B junction, and can be used as standalone method to detect (-)TRS-containing RNA (or in conjunction with whole genome -vRNA TRS). The libraries approach follows the same -vRNA TCS method as above. (-)TRS-specific libraries are sequenced with PE 2×300 flow cells to obtain longer R2 reads.

**3’OH-seq (3’hydroxyl sequencing).** A 5’rApp and 3’NH_2_ RNA linker (5′-rAppCTGTAGGCACCATCAAT–NH_2_-3’, NEB S1315S) was used to ligate to RNA 3’OH termini with standard T4 RNA ligase 1 reaction (NEB M0437M). Following RNA-RNA ligation and purification, standard ClickSeq libraries were constructed with 1:35 AzidoNTP-dNTP ratio and RT primer targeting RNA linker (5’-GTG ACT GGA GTT CAG ACG TGT GCT CTT CCG ATC TAT TGA TGG TGC CTA CAG-3’). The above-described slow “*in situ*” annealing was used to improve on-target priming. PCR-amplified, gel-selected libraries are pair-end sequenced with at least 150 bases from R2 reads.

**-vRNA poly(U) sequencing.** 5 primers (**Supplemental data S1)** are designed to be located > 25 nts. downstream of hypothetical -vRNA 5’poly(U) header, and can be used as standalone method to detect (-)5’polyU headers or sequences extends beyond 5’ends. The libraries approach follows the same -vRNA TCS method as above. (-)poly(U) libraries are sequenced with PE 2×300 flow cels to obtain R2 reads.

### Bioinformatics

#### -vRNA TCS general mapping

Raw data processing and mapping generally follows previous established pipeline^52^. Raw reads (R1) sequenced from -vRNA TCS are first processed with *fastp*^53^ to remove adapters, and potential primer sequences: *(-a AGATCGGAAGAGC -l 30 -U -- umi_loc read1 --umi_len 14, -t 30*). This is followed by mapping to viral genome (NCBI: NC_045512.2) with bowtie2 ^54^(--local). The strand-specific +vRNA and -vRNA reads are separated using samtools^55^ based on SAM flags (+vRNA: -F 20, -vRNA: -f 16).

#### Primer quantification

We adapted a previously established bioinformatic pipeline “*TCS*” (https://github.com/andrewrouth/TCS) to detect primer sequences from R2 of -vRNA TCS libraries and evaluate primer performance (*-p PMQ*). We further de-duplexed the reads contains individual primer with *umi-tools*^56^ to ensure minimal PCR bias.

#### Mutation profiling

The reads that mapped to +vRNA/-vRNA genome are first de-duplexed with *umi-tools*^56^, and subsequently processed with established pipeline “*vPARCL-call*” ^57^ (https://github.com/andrewrouth/vPARCL_call) to profile the mutations on both strands of viral RNAs.

#### (-) TRS detection

To detect TRS-containing reads (**Fig. S2a)**, the fastp^53^-processed R2 reads are first converted to reverse complementary sequences. *Cutadapt*^58^ was used to detect and trim the 20 base (-)TRS-L seed sequence (-b TTAGAGAACAGATCTACAAG -O 18 --action trim -e 0.1). The remaining of (-)TRS-L-containing reads were mapped to antigenome as above. After de-duplex^56^, 3’coverage of mapped reads were extracted with bedtools^59^.

#### RNA recombination

-vRNA TCS generated reads were mapped for RNA recombination events with *ViReMa*^20,60^ v.0.31 (https://github.com/andrewrouth/ViReMa) with previous established pipelines^13^ (--ErrorDensity 2,30 --Seed 25 --Defuzz 0 –X 3). ViReMa-captured deletion and insertion events were further filtered by a minimal distance of 3 nts. This 3 nts. minimal distance threshold removes the very short 1-2 nts. deletion and insertion events, which are likely the result of sequencing artifacts. As previously described^13^, global recombination frequency is characterized by “JFreq” (junction frequency: total detected recombination junction / 10^4^ sequenced viral reads), while local recombination frequency is characterized by local recombination percentage (local recombination event / local depth). To compare -vRNA and +vRNA recombination events, previously published +vRNA recombination datasets^13^ are re- analyzed with the same criteria and 3 nts. minimum distance. As described before, the new analysis here avoid potential artifacts of microdeletion and microinsertion, and therefore reports different JFreq from previous studies^13^. All recombination events (deletion, micro-deletion, swith-back, fusion) are detected in a 5’-3’ direction from RNA template. Deletions (≥25 nts.) and micro-deletions (3-24 nts.) are detected as a 5’ upstream to 3’ downstream jump on -vRNA (**Fig. 4e**). Switch-backs are detected as a 5’ downstream to 3’ upstream fusion/switch-back on -vRNA (**Fig. 4j**). Fusions are detected as a 5’-vRNA to 3’+vRNA fusion (**Fig. S6a**). For all recombination analysis (deletions, switch-backs, fusions), -vRNA 5’polyU and +vRNA 3’polyA sequences are excluded as sequence homogeneity prevents accurate mapping.

#### Nucleotide composition at junction

For both -vRNA and +vRNA, nucleotide composition was calculated with previously established method ^13,61^, with junction marked as “0” position and “start site” -25∼-1 as donor sequences and “stop site” 1∼25 as acceptor sequences. For deletion, micro-deletion and swith-back events, nucleotide percentage were weighted by event frequencies, and excluded sgmRNA events. For fusion events, since 3-4 fusion events comprised of the majority, nucleotide percentage were not weighted.

#### 3’OH signatures of viral genome

Following 3’OH-seq, the fastP processed R2 reads were first filtered and trimmed by RNA linker seed sequence with *cutadapt*^58^ (-a CTGTAGGCACCATCAAT -e 0.1 -O 15 -m 30). The trimmed seed-containing R2 reads were reverse-complemented first then mapped to viral genome with bowtie2^54^, de-duplexed with UMI-tools^56^, and extracted 3’ coverage with bedtools^59^, as described before. 3’OH sites on +vRNA or -vRNA are separated based on SAM flags as described above. Signals are normalized to 1M viral reads.

#### +vRNA 3’poly(A) tail length

Following 3’OH-seq and initial data processing as stated above, the trimmed and reverse-complemented reads are mapped to a custom viral genome with 200 additional As at 3’end. The mapped, de-duplexed reads are then filtered and trimmed by “seed2” sequence located upstream of +vRNA 3’poly(A) (**Fig. 6a**) with *cutadapt*^58^ (-g AGCTTCTTAGGAGAATGACA -e 0.1 -O 18). Poly(A) length is counted with custom script “*countAlength.py*”, which counts the A-tail from 5’ to 3’ until two consecutive non-A nucleotides (-A –min 3).

#### -vRNA 5’poly(U) header length and recombination

Following -vRNA poly(U) sequencing, fastP processed R2 reads were first reverse complemented, then filtered and trimmed by -vRNA poly(U) “seed2” sequence located between priming site and poly(U) (**Fig. 6d**) with *cutadapt*^58^ (-g GTCATTCTCCTAAGAAGCTATTAAA -e 0.1 -O 20). Poly(U) length is counted the custom script “*countAlength.py*”, which counts the U-header from 3’ to 5’ until two consecutive non-U nucleotides (-T --min 3 -revcom). Only U headers longer than 3 Us are considered as an authentic U header. To map the recombinant sequence beyond the 5’ of poly(U), poly(U) headers are trimmed from poly(U) containing reads and the remaining reads were mapped to a custom viral genome without poly(A) to prevent mapping artifacts. The mapped recombination reads are then separated by strand using method described above.

#### -vRNA 3’(-)TRS recombination

Following 3’OH-seq, the mapped and de-duplexed -vRNA reads are filtered and trimmed by -vRNA TRS-L “seed2” sequence (**Fig. S8a**) with *cutadapt*^58^ (-g GGAAGGTATAAACCTTTAAT -e 0.1 -O 18). This is followed by using custom script “*countAlength.py*” to detect any recombinant RNA beyond 3’ of (-)TRS (-N --min 3). Any additional sequences were mapped to custom viral genome without poly(A). There are only short oligonucleotides beyond 3’ (-)TRS, which may be a result of sequencing artifact. No viral mapping was found.

## Acknowledgement

Research was supported by grants from NIAID of the NIH (AI168232 to ALR/VDM, AI153602 to VDM, AI200317 to MSS/VDM, AI185849 to CN, and U19AI171413 to VDM). ZY and ALR was supported by an Institute of Human Infection and Immunity at UTMB COVID-19 Research Fund. Research was also supported by Burroughs Wellcome Fund (Investigators in Pathogenesis of Infectious Disease) to VDM.

## Reference

1 Sawicki, S. G., Sawicki, D. L. & Siddell, S. G. A contemporary view of coronavirus transcription. Journal of virology 81, 20–29 (2007). 10.1128/JVI.01358-06

2 Sawicki, S. G. & Sawicki, D. L. Coronavirus transcription: a perspective. Curr Top Microbiol Immunol 287, 31–55 (2005). 10.1007/3-540-26765-4_2

3 Sethna, P. B., Hung, S. L. & Brian, D. A. Coronavirus subgenomic minus-strand RNAs and the potential for mRNA replicons. Proc Natl Acad Sci U S A 86, 5626–5630 (1989). 10.1073/pnas.86.14.5626

4 Brian, D. A. & Baric, R. S. Coronavirus genome structure and replication. Curr Top Microbiol Immunol 287, 1–30 (2005). 10.1007/3-540-26765-4_1

5 Wu, H. Y. & Brian, D. A. Subgenomic messenger RNA amplification in coronaviruses. Proc Natl Acad Sci U S A 107, 12257–12262 (2010). 10.1073/pnas.1000378107

6 Sola, I., Almazan, F., Zuniga, S. & Enjuanes, L. Continuous and Discontinuous RNA Synthesis in Coronaviruses. Annu Rev Virol 2, 265–288 (2015). 10.1146/annurev-virology-100114-055218

7 Bartas, M. et al. Unheeded SARS-CoV-2 proteins? A deep look into negative-sense RNA. Brief Bioinform 23 (2022). 10.1093/bib/bbac045

8 Tyson, J. R. et al. Improvements to the ARTIC multiplex PCR method for SARS-CoV-2 genome sequencing using nanopore. bioRxiv (2020). 10.1101/2020.09.04.283077

9 Jaworski, E. et al. Tiled-ClickSeq for targeted sequencing of complete coronavirus genomes with simultaneous capture of RNA recombination and minority variants. Elife 10 (2021). 10.7554/eLife.68479

10 Routh, A., Head, S. R., Ordoukhanian, P. & Johnson, J. E. ClickSeq: Fragmentation-Free Next-Generation Sequencing via Click Ligation of Adaptors to Stochastically Terminated 3’-Azido cDNAs. Journal of molecular biology 427, 2610–2616 (2015). 10.1016/j.jmb.2015.06.011

11 Jaworski, E. et al. Tiled-ClickSeq for targeted sequencing of complete coronavirus genomes with simultaneous capture of RNA recombination and minority variants. Elife 10, e68479 (2021). 10.7554/eLife.68479

12 Zhao, Y. et al. The strand-biased transcription of SARS-CoV-2 and unbalanced inhibition by remdesivir. iScience 24, 102857 (2021). 10.1016/j.isci.2021.102857

13 Zhou, Y. et al. SARS-CoV-2 EndoU-ribonuclease regulates RNA recombination and impacts viral fitness. Nature communications 17, 280 (2025). 10.1038/s41467-025-67001-2

14 Bazak, L. et al. A-to-I RNA editing occurs at over a hundred million genomic sites, located in a majority of human genes. Genome Res 24, 365–376 (2014). 10.1101/gr.164749.113

15 Pecori, R., Di Giorgio, S., Paulo Lorenzo, J. & Nina Papavasiliou, F. Functions and consequences of AID/APOBEC-mediated DNA and RNA deamination. Nature reviews. Genetics 23, 505–518 (2022). 10.1038/s41576-022-00459-8

16 Enjuanes, L., Almazan, F., Sola, I. & Zuniga, S. Biochemical aspects of coronavirus replication and virus-host interaction. Annu Rev Microbiol 60, 211–230 (2006). 10.1146/annurev.micro.60.080805.142157

17 Otter, C. J. et al. SARS-CoV-2 nsp15 endoribonuclease antagonizes dsRNA-induced antiviral signaling. Proceedings of the National Academy of Sciences of the United States of America 121, e2320194121 (2024). 10.1073/pnas.2320194121

18 Caobi, A. et al. SARS-CoV-2 nsp15 enhances viral virulence by subverting host antiviral defenses. Proceedings of the National Academy of Sciences 122, e2426528122 (2025). 10.1073/pnas.2426528122

19 Sotcheff, S. et al. ViReMa: A Virus Recombination Mapper of Next-Generation Sequencing data characterizes diverse recombinant viral nucleic acids. bioRxiv, 2022.2003.2012.484090 (2022). 10.1101/2022.03.12.484090

20 Routh, A. & Johnson, J. E. Discovery of functional genomic motifs in viruses with ViReMa-a Virus Recombination Mapper-for analysis of next-generation sequencing data. Nucleic acids research 42, e11 (2014). 10.1093/nar/gkt916

21 Vu, M. N. et al. QTQTN motif upstream of the furin-cleavage site plays a key role in SARS-CoV-2 infection and pathogenesis. Proceedings of the National Academy of Sciences of the United States of America 119, e2205690119 (2022). 10.1073/pnas.2205690119

22 Malone, B., Urakova, N., Snijder, E. J. & Campbell, E. A. Structures and functions of coronavirus replication-transcription complexes and their relevance for SARS-CoV-2 drug design. Nature reviews. Molecular cell biology 23, 21–39 (2022). 10.1038/s41580-021-00432-z

23 Wang, X. & Zhu, B. SARS-CoV-2 nsp15 preferentially degrades AU-rich dsRNA via its dsRNA nickase activity. Nucleic acids research 52, 5257–5272 (2024). 10.1093/nar/gkae290

24 Frazier, M. N. et al. Flipped over U: structural basis for dsRNA cleavage by the SARS-CoV-2 endoribonuclease. Nucleic acids research 50, 8290–8301 (2022). 10.1093/nar/gkac589

25 Hofmann, M. A. & Brian, D. A. The 5’ end of coronavirus minus-strand RNAs contains a short poly(U) tract. Journal of virology 65, 6331–6333 (1991). 10.1128/JVI.65.11.6331-6333.1991

26 Kim, D. et al. The Architecture of SARS-CoV-2 Transcriptome. Cell 181, 914–921 e910 (2020). 10.1016/j.cell.2020.04.011

27 Jia, Y. et al. Sequencing introduced false positive rare taxa lead to biased microbial community diversity, assembly, and interaction interpretation in amplicon studies. Environ Microbiome 17, 43 (2022). 10.1186/s40793-022-00436-y

28 Lin, Y. J., Liao, C. L. & Lai, M. M. Identification of the cis-acting signal for minus-strand RNA synthesis of a murine coronavirus: implications for the role of minus-strand RNA in RNA replication and transcription. Journal of virology 68, 8131–8140 (1994). 10.1128/JVI.68.12.8131-8140.1994

29 den Boon, J. A., Nishikiori, M., Zhan, H. & Ahlquist, P. Positive-strand RNA virus genome replication organelles: structure, assembly, control. Trends Genet 40, 681–693 (2024). 10.1016/j.tig.2024.04.003

30 Liu, Z. et al. Identification of Common Deletions in the Spike Protein of Severe Acute Respiratory Syndrome Coronavirus 2. Journal of virology 94 (2020). 10.1128/JVI.00790-20

31 Lau, S. Y. et al. Attenuated SARS-CoV-2 variants with deletions at the S1/S2 junction. Emerg Microbes Infect 9, 837–842 (2020). 10.1080/22221751.2020.1756700

32 Ogando, N. S. et al. SARS-coronavirus-2 replication in Vero E6 cells: replication kinetics, rapid adaptation and cytopathology. J Gen Virol 101, 925–940 (2020). 10.1099/jgv.0.001453

33 Hackbart, M., Deng, X. & Baker, S. C. Coronavirus endoribonuclease targets viral polyuridine sequences to evade activating host sensors. Proceedings of the National Academy of Sciences of the United States of America 117, 8094–8103 (2020). 10.1073/pnas.1921485117

34 Deng, X. et al. Coronavirus nonstructural protein 15 mediates evasion of dsRNA sensors and limits apoptosis in macrophages. Proceedings of the National Academy of Sciences of the United States of America 114, E4251–E4260 (2017). 10.1073/pnas.1618310114

35 Kindler, E. et al. Early endonuclease-mediated evasion of RNA sensing ensures efficient coronavirus replication. PLoS Pathog 13, e1006195 (2017). 10.1371/journal.ppat.1006195

36 Deng, X. et al. Coronavirus Endoribonuclease Activity in Porcine Epidemic Diarrhea Virus Suppresses Type I and Type III Interferon Responses. Journal of virology 93 (2019). 10.1128/JVI.02000-18

37 Bianco, C. et al. Genetic innovation in coronaviruses driven by a viral nuclease. bioRxiv, 2026.2008.2015.744938 (2026). 10.64898/2026.08.15.744938

38 Totura, A. L. & Baric, R. S. SARS coronavirus pathogenesis: host innate immune responses and viral antagonism of interferon. Curr Opin Virol 2, 264–275 (2012). 10.1016/j.coviro.2012.04.004

39 Zust, R. et al. Ribose 2’-O-methylation provides a molecular signature for the distinction of self and non-self mRNA dependent on the RNA sensor Mda5. Nat Immunol 12, 137–143 (2011). 10.1038/ni.1979

40 Anderson-Daniels, J. et al. Loss of nsp14-exonuclease activity impairs the replication, proofreading, fitness, and pathogenesis of SARS-CoV-2. mBio 17, e0007326 (2026). 10.1128/mbio.00073-26

41 Graham, R. L. et al. A live, impaired-fidelity coronavirus vaccine protects in an aged, immunocompromised mouse model of lethal disease. Nat Med 18, 1820–1826 (2012). 10.1038/nm.2972

42 Menachery, V. D. et al. Pathogenic influenza viruses and coronaviruses utilize similar and contrasting approaches to control interferon-stimulated gene responses. mBio 5, e01174–01114 (2014). 10.1128/mBio.01174-14

43 Schindewolf, C. et al. SARS-CoV-2 Uses Nonstructural Protein 16 To Evade Restriction by IFIT1 and IFIT3. Journal of virology 97, e0153222 (2023). 10.1128/jvi.01532-22

44 Hur, S. Double-Stranded RNA Sensors and Modulators in Innate Immunity. Annu Rev Immunol 37, 349–375 (2019). 10.1146/annurev-immunol-042718-041356

45 Katze, M. G., Fornek, J. L., Palermo, R. E., Walters, K. A. & Korth, M. J. Innate immune modulation by RNA viruses: emerging insights from functional genomics. Nat Rev Immunol 8, 644–654 (2008). 10.1038/nri2377

46 Nikonov, A. et al. RIG-I and MDA-5 detection of viral RNA-dependent RNA polymerase activity restricts positive-strand RNA virus replication. PLoS Pathog 9, e1003610 (2013). 10.1371/journal.ppat.1003610

47 Wang, M. et al. A Polyuridine Insertion in the 3’ Untranslated Region of Classical Swine Fever Virus Activates Immunity and Reduces Viral Virulence in Piglets. Journal of virology 94 (2020). 10.1128/JVI.01214-19

48 Schnell, G., Loo, Y. M., Marcotrigiano, J. & Gale, M., Jr. Uridine composition of the poly-U/UC tract of HCV RNA defines non-self recognition by RIG-I. PLoS Pathog 8, e1002839 (2012). 10.1371/journal.ppat.1002839

49 Chi, X. et al. SARS-CoV-2 Nsp15 endoribonuclease subverts host defenses to enhance viral fitness in lung cells. Journal of virology 99, e0117525 (2025). 10.1128/jvi.01175-25

50 Caobi, A. et al. SARS-CoV-2 nsp15 enhances viral virulence by subverting host antiviral defenses. Proc Natl Acad Sci U S A 122, e2426528122 (2025). 10.1073/pnas.2426528122

51 Jaworski, E. & Routh, A. in Next Generation Sequencing: Methods and Protocols (eds Steven R. Head, Phillip Ordoukhanian, & Daniel R. Salomon) 71–85 (Springer New York, 2018).

52 Zhou, Y. & Routh Andrew, L. Ordered release of genomic RNA during icosahedral virus disassembly. Journal of virology 0, e00053–00026 (2026). 10.1128/jvi.00053-26

53 Chen, S., Zhou, Y., Chen, Y. & Gu, J. fastp: an ultra-fast all-in-one FASTQ preprocessor. Bioinformatics 34, i884–i890 (2018). 10.1093/bioinformatics/bty560

54 Langmead, B. & Salzberg, S. L. Fast gapped-read alignment with Bowtie 2. Nat Methods 9, 357–359 (2012). 10.1038/nmeth.1923

55 Li, H. et al. The Sequence Alignment/Map format and SAMtools. *Bioinformatics (Oxford*, England) 25, 2078–2079 (2009). 10.1093/bioinformatics/btp352

56 Smith, T., Heger, A. & Sudbery, I. UMI-tools: modeling sequencing errors in Unique Molecular Identifiers to improve quantification accuracy. Genome Res 27, 491–499 (2017). 10.1101/gr.209601.116

57 Zhou, Y. & Routh, A. Mapping RNA-capsid interactions and RNA secondary structure within virus particles using next-generation sequencing. Nucleic acids research 48, e12 (2020). 10.1093/nar/gkz1124

58 Martin, M. Cutadapt removes adapter sequences from high-throughput sequencing reads. EMBnet.journal; Vol 17, No 1: Next Generation Sequencing Data AnalysisDO *-* 10.14806/ej.17.1.200 (2011).

59 Quinlan, A. R. & Hall, I. M. BEDTools: a flexible suite of utilities for comparing genomic features. Bioinformatics 26, 841–842 (2010). 10.1093/bioinformatics/btq033

60 Sotcheff, S. et al. ViReMa: a virus recombination mapper of next-generation sequencing data characterizes diverse recombinant viral nucleic acids. Gigascience 12 (2023). 10.1093/gigascience/giad009

61 Gribble, J. et al. The coronavirus proofreading exoribonuclease mediates extensive viral recombination. PLoS pathogens 17, e1009226 (2021). 10.1371/journal.ppat.1009226

