## Supplemental Data for "Resolving the SARS-CoV-2 antigenome reveals stand-specific regulation of viral RNAs"

[#]Co-corresponding Authors**:** Yiyang Zhou (Yiyang.zhou@emory.edu); Vineet D. Menachery (Vineet.D.Menachery@emory.edu)

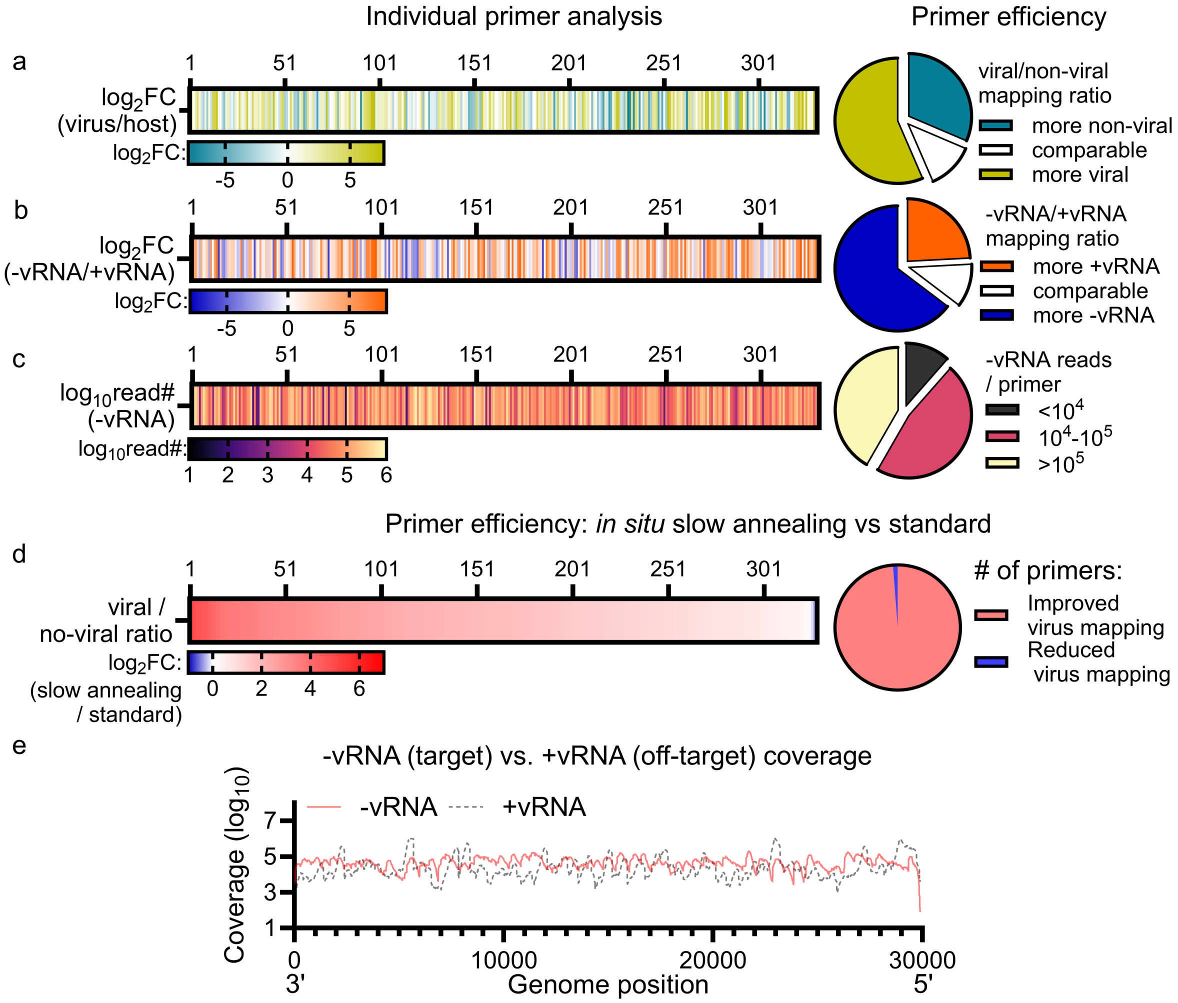


**Figure S1. -vRNA TCS primer validation and method development.** (a-c) Primer performance analysis showing individual primers’ efficiency (log2 fold change (FC)) in capturing (a) viral vs. non-viral RNA; (b) –vRNA vs. +vRNA; and (c) number of -vRNA reads ($log^{10}$) delivered by each primer; (d) Primer performance analysis showing individual primers’ efficiency (log2 fold change (FC)) of viral targeting, when using the slow *in situ* annealing method. (e) Genome coverage of +vRNA (gray dotted line) versus -vRNA (red line) using -vRNA TCS, normalized to 50M total reads (N=3 biological repeats). Results show uniform mapping across -vRNA template despite >1000-fold excess of +vRNA in samples.

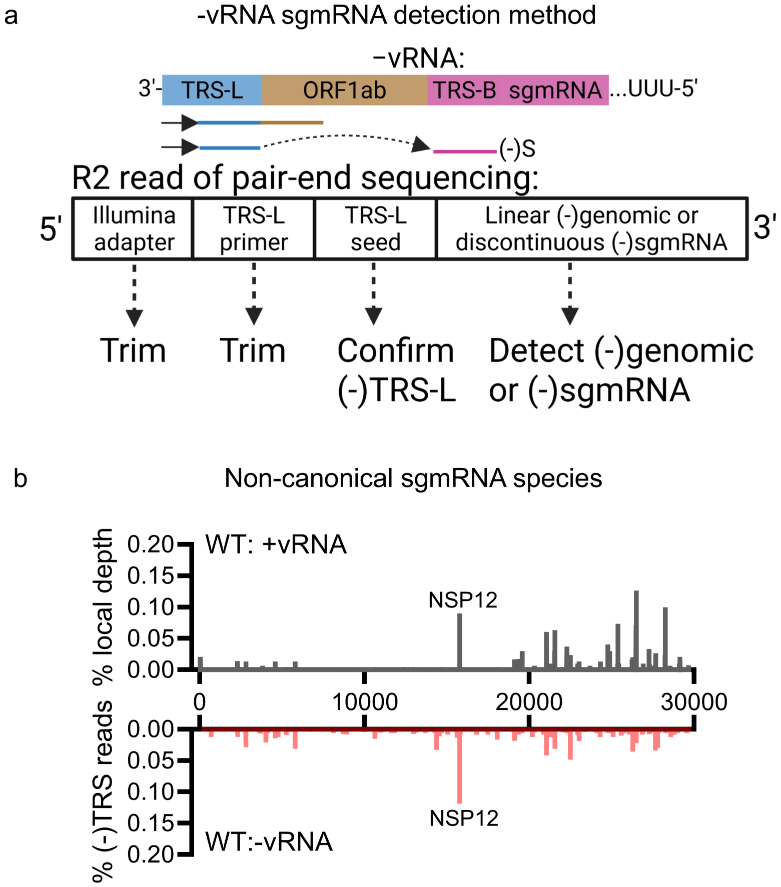


**Figure S2. Detecting (-)sgmRNA landscape and non-canonical sgmRNA species.** (a) Schematic of the (-)sgmRNA detection methods. After pair-end sequencing, the (-)TRS-L seed sequence is used to detect (-)TRS-leader and downstream sequences are used to map for either linear full length antigenome or discontinuous (-)sgmRNA species. (b) The direct detection approach identified low abundance non-canonical (-)sgmRNA and their relative abundance of all (-)TRS-L-containing reads. This landscape matches ViReMa-detected non-canonical (+)sgmRNA landscapes including a prominent NSP12 non-canonical sgmRNA species that mirrored on both strands.

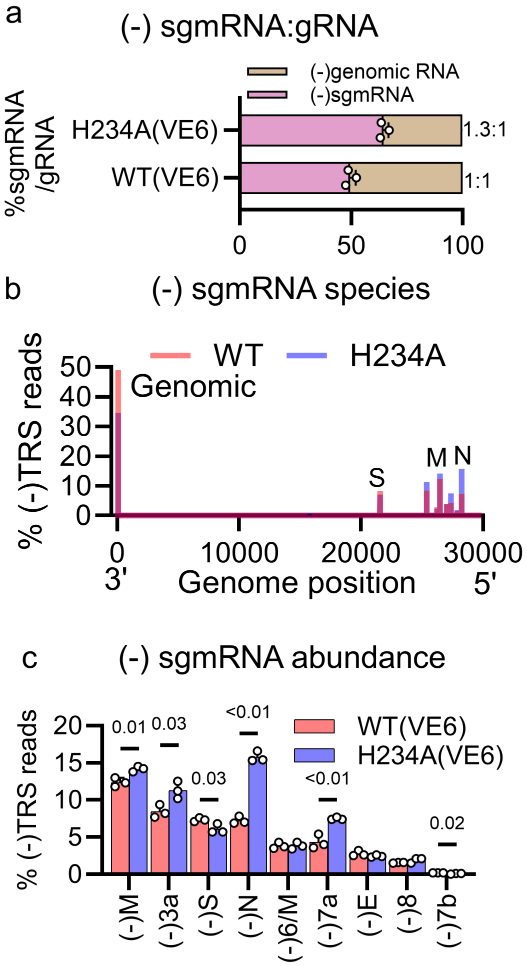


**Figure S3. Loss of NSP15 activity alters (-)sgmRNA landscape**. (a)The relative ratios for $NSP15^{H234A}$ and WT between full length genomic RNA (pink) and sgmRNA (brown) showed more (-)sgmRNA abundance for the mutant. (b) Canonical (-)sgmRNA landscape in WT (red) and $NSP15^{H234A}$ (blue) infection, full length antigenome and (-)sgmRNAs were concurrently detected by -vRNA TCS. (c) Direct comparison (-)sgmRNA from WT (red) and $NSP15^{H234A}$ (blue) show a shift in species abundance with both increases (M, 3a, N, and 7a) and decreases (S) in the mutant.

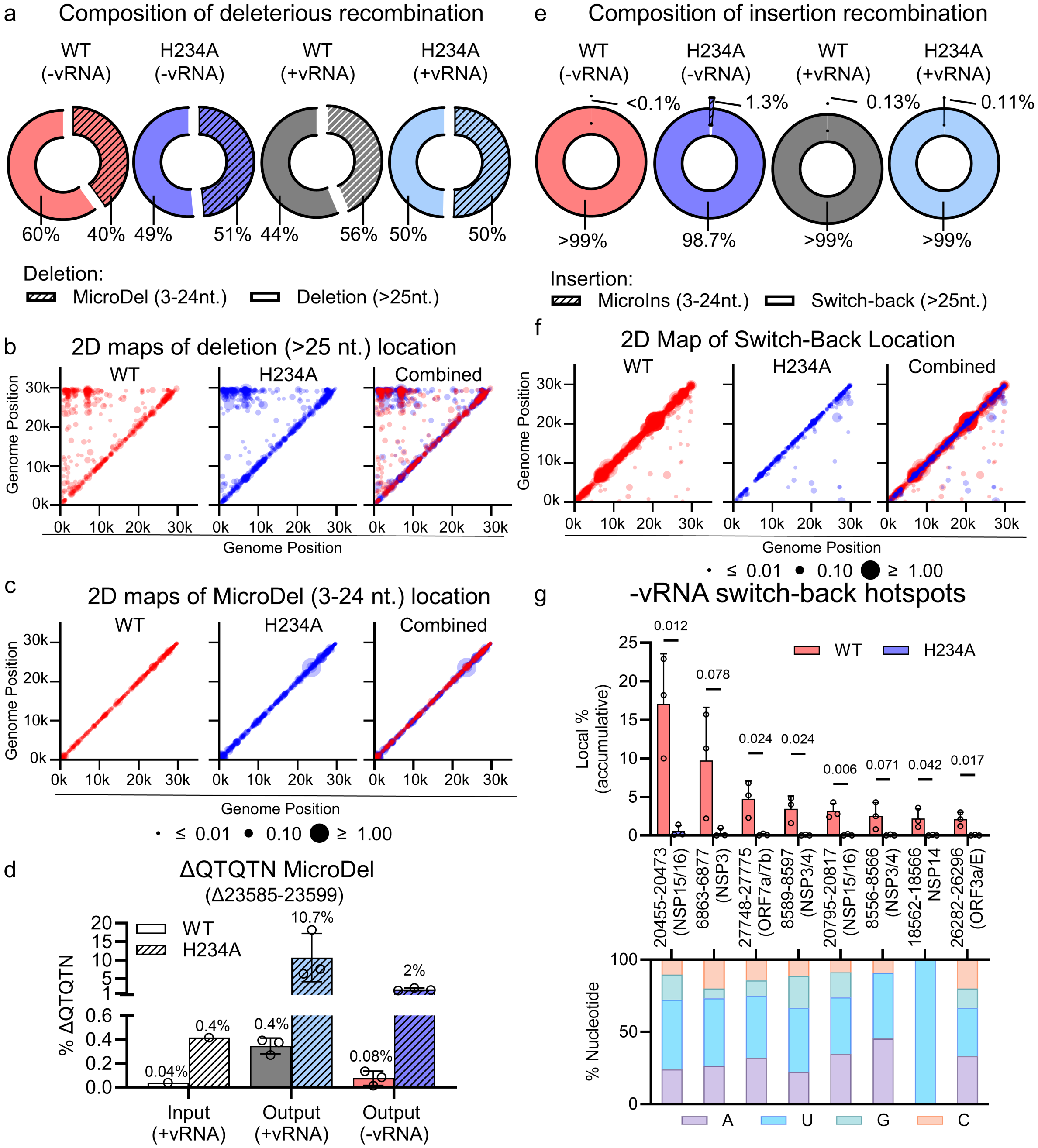


**Figure S4. SARS-CoV-2 -vRNA recombination is regulated by NSP15.** (a) Composition of deleterious recombination events for -vRNA and +vRNA comparing WT (red/grey) and $NSP15^{H234A}$(blue/ light blue). (b) Two-dimension maps show the genomic distribution of -vRNA deletions (>25 nt) for WT (red), $NSP15^{H234A}$ (blue), and combined. (c) Two-dimension maps show the genomic distribution of -vRNA micro-deletions (3-24 nt.) for WT (red), $NSP15^{H234A}$ (blue), and combined. (d) Δ23585-23599 (QTQTN) frequencies in input virus (P1), and output virus (P2 infection). In output, +vRNA accumulates 5-fold more deletion than -vRNA. (e)The composition of insertion recombination events for -vRNA and +vRNA comparing WT (red/grey) and $NSP15^{H234A}$(blue/ light blue) contained mostly switch-back events (>25 nt.). (f) Two-dimension maps show the genomic distribution of -vRNA switch-backs (>25 nt.) for WT (red), $NSP15^{H234A}$ (blue), and combined. (g)The eight most abundant switch-back events (top) on WT (red) and $NSP15^{H234A}$ (blue) -vRNA. All show clear reduction in the mutant. These switch-back junctions (bottom) are all found to be U-rich or A/U-rich sequences.

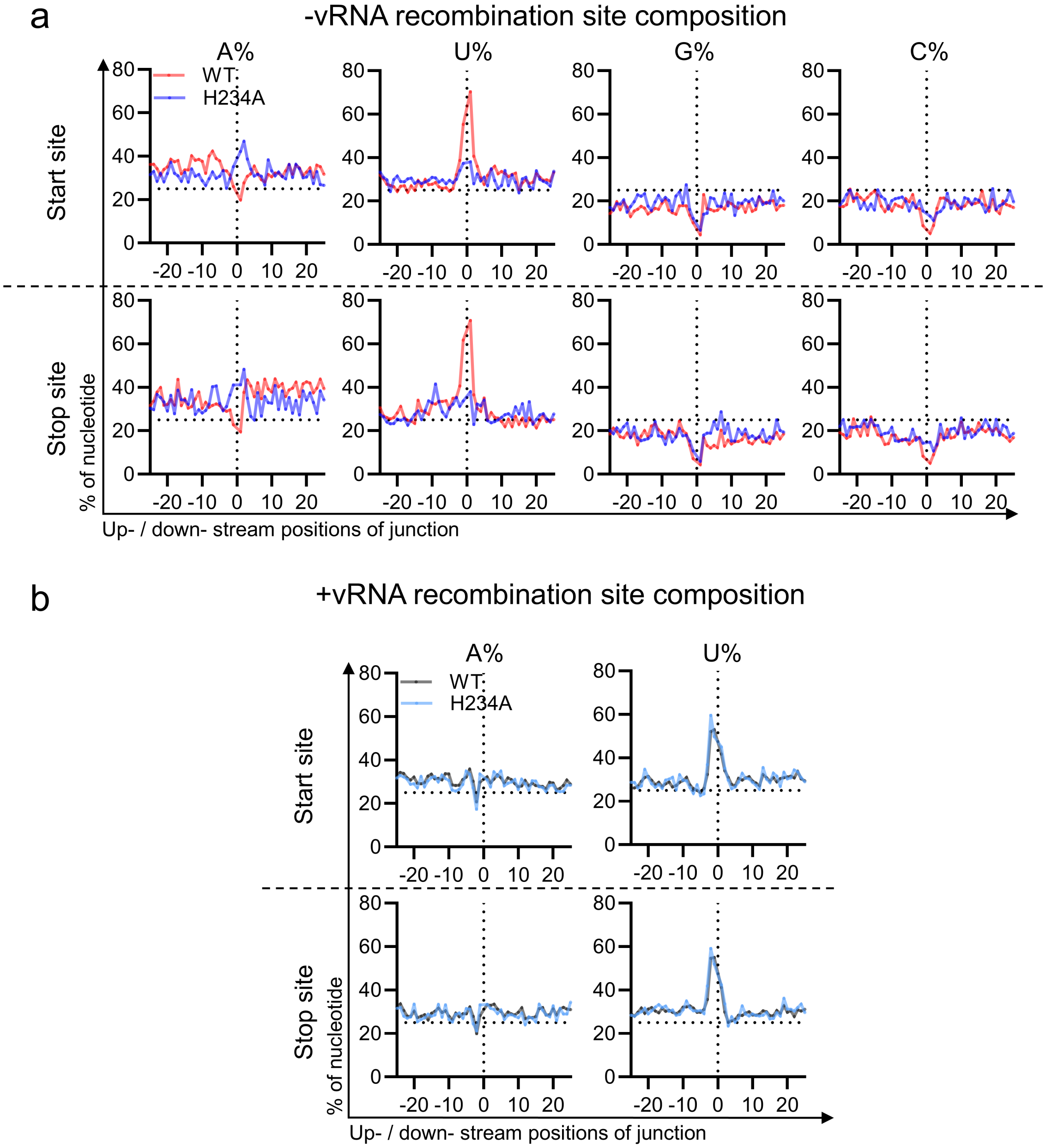


**Figure S5. The nucleotide composition of -vRNA and +vRNA recombination sites.** (a) Composition of nucleotides (A, U, C, G) at recombination junction start (top) and stop (bottom) sites from WT (red) and $NSP15^{H234A}$ (blue) on -vRNA relative to the junction site. Results show loss of U-rich selection in $NSP15^{H234A}$ recombination on -vRNA compared to WT. (b) Composition of nucleotides (A, U) at recombination junction start (top) and stop (bottom) sites from WT (red) and $NSP15^{H234A}$ (blue) on -vRNA relative to the junction site. Results show no change in U-rich selection in $NSP15^{H234A}$ recombination on +vRNA compared to WT.

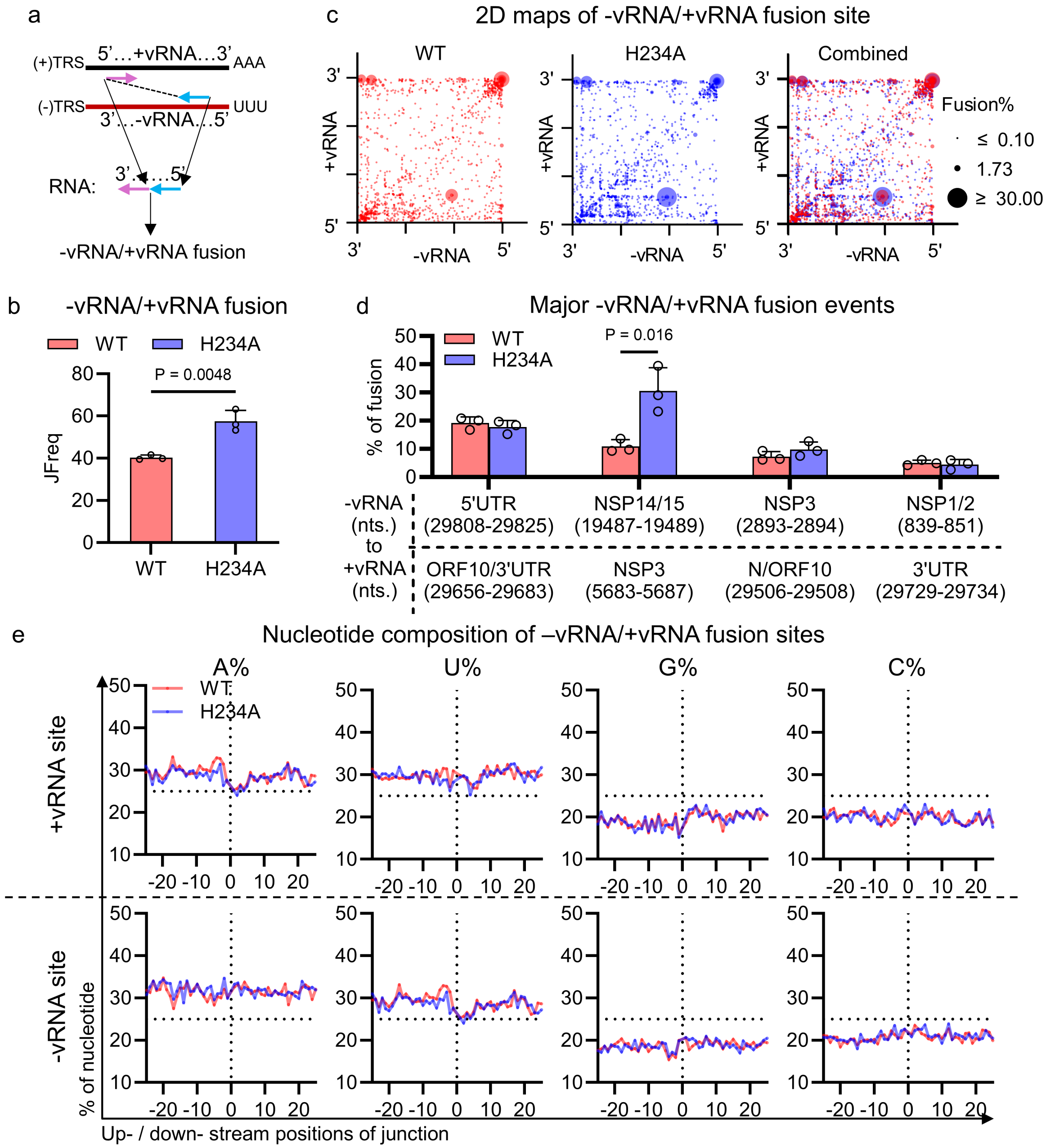


**Figure S6. -vRNA template switches with +vRNA resulting in fusion events.** (a)Schematic of -vRNA/+vRNA fusion recombination events which are detected as 3’-vRNA/5’+vRNA junctions. Created with BioRender. (b) Abundance of -vRNA/+vRNA fusions for WT (red) and $NSP15^{H234A}$ (blue) as measured by JFreq. (c)Two-dimension maps of the distribution of fusion events for WT (red), $NSP15^{H234A}$ (blue) and combined showing similar genomic locations of -vRNA/+vRNA fusions. (d)-vRNA/+vRNA fusions were enriched at four genomic locations on -vRNA and +vRNA sites. (e) Nucleotide composition (A, U, G, C) at -vRNA/+vRNA fusion sites for WT (red) and $NSP15^{H234A}$ (blue) at the junction site. Results show no evidence of nucleotide selection for fusion recombination on -vRNA or +vRNA.

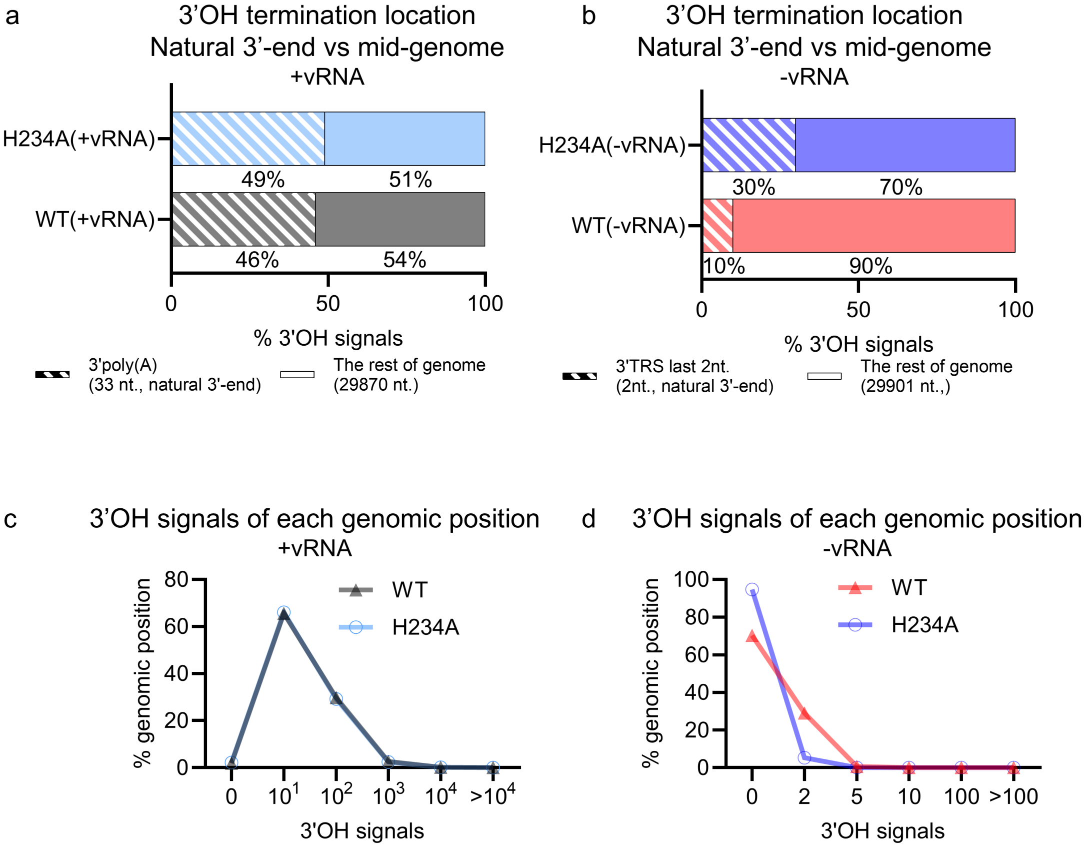


**Figure S7. 3’OH-seq signals differentiate between +vRNA and -vRNA.** (a-b) Examining the 3’OH signals between natural 3’-ends (expected) and mid-genome (unexpected) for (a) +vRNA and (b) -vRNA between WT (grey/red) and $NSP15^{H234A}$ (light blue/blue). (c-d) Frequency distribution of 3’OH signals of each nucleotide position on (c) +vRNA and (d) -vRNA for WT (grey/red) and $NSP15^{H234A}$ (light blue, blue).

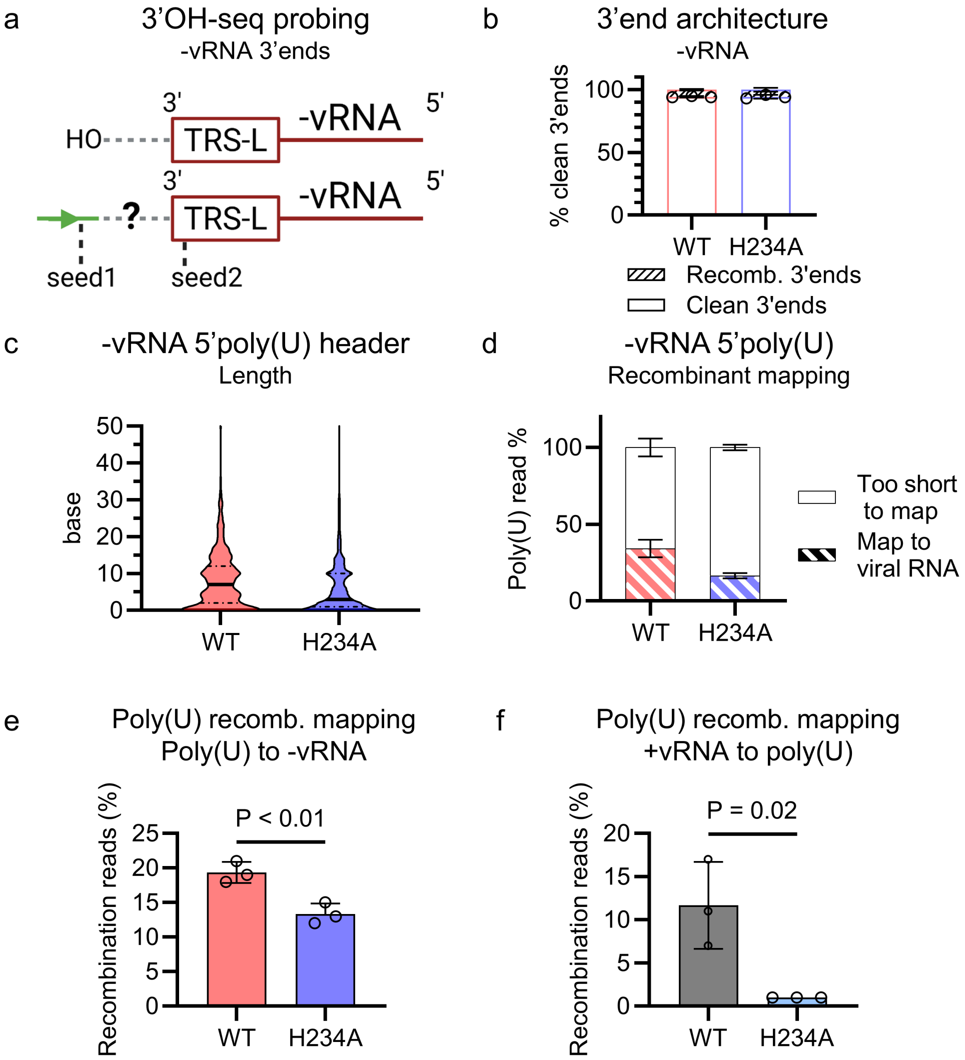


**Figure S8. SARS-CoV-2 -vRNA possesses clean 3’-ends and recombinant 5’-ends.** (a) Schematic of using 3’OH-seq to probe -vRNA 3’-end structure. By sequencing from RNA adapter (seed1), we map reads that contain (-)TRS-L (seed2) and capture the 3’ ends of the -vRNA. Created with BioRender. (b) 3’-end architecture of -vRNA showing that both WT (red) and $NSP15^{H234A}$ (blue) primarily terminated at the 3’ of (-)TRS-L (open bar) with minimal recombinant sequences (hatched bar). (c) Examination of 5’-poly(U) header length on -vRNA from WT (red) and $NSP15^{H234A}$ (blue) with average represented by black line. (d) Percentage of -vRNA 5’-polyU reads mapping to viral RNA (hatched) or too short to map (open) for WT (red) or $NSP15^{H234A}$ (blue). (e) Percentage of polyU recombination reads mapping to -vRNA for WT (red) and $NSP15^{H234A}$ (blue). (f) Percentage of polyU recombination reads mapping to +vRNA for WT (grey) and $NSP15^{H234A}$ (light blue).

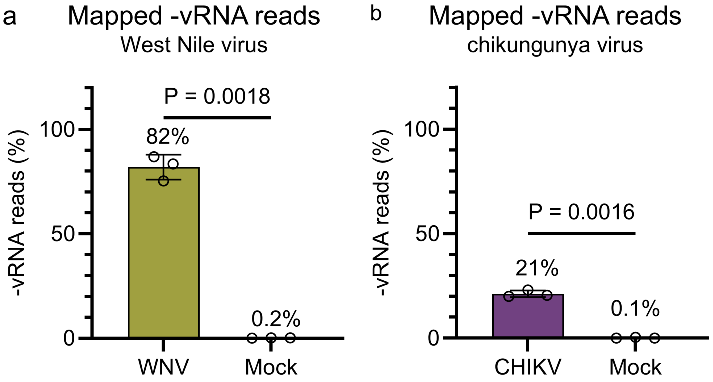


**Fig. S9. -vRNA TCS maintained good low false positive rate when detecting -vRNA.** (a) Using WNV -vRNA TCS, 82% reads (olive) are mapped to WNV -vRNA with infection samples (N=3). ~0.2% reads are map to -vRNA with mock infected samples (white, N=3), (b) Using CHIKV -vRNA TCS, 21% of reads (purple, N=3) are mapped to CHIKV -vRNA with infection samples (N=3), while ~0.1% with mock infected samples (white, n=3).
